# Macrophage factors that restrict *Staphylococcus aureus* growth identified through an image-based CRISPR screen

**DOI:** 10.64898/2026.12.09.771944

**Authors:** Valeria M. Reyes Ruiz, Juan P. Barraza, Callie B. Valtierra, Jeffrey A. Freiberg, Joshua A. Bauer, Thomas P. Hasaka, Merrick Hunter, Owen Burroughs, Sydney D. Miquelon, Bradley E. Akin, Laura Stevens, Tegy Vadakkan, Rocío Tapia, Catherine S. Leasure, Siyuan Ma, Matthias Kneussel, Johan W. Jonker, Andrew Olive, Ruben Martinez-Barricarte, Janet G. Markle, Matthew Tyska, Eric P. Skaar

**Affiliations:** Department of Pathobiological Sciences, University of Wisconsin-Madison, Madison, WI, USA; Department of Pathology, Microbiology, and Immunology, Vanderbilt University Medical Center, Nashville, TN, USA; Vanderbilt Institute for Infection, Immunology and Inflammation, Vanderbilt University Medical Center, Nashville, TN, USA; Division of Infectious Diseases, Department of Medicine, Vanderbilt University Medical Center, Nashville, TN, USA; Vanderbilt Institute of Chemical Biology, Vanderbilt University, Nashville, TN, USA; Department of Biochemistry, Vanderbilt University, Nashville, TN, USA; Cell Imaging Shared Resources (CISR), Vanderbilt University, Nashville, TN, USA; Department of Cell and Developmental Biology, Vanderbilt University School of Medicine, Nashville, TN, USA; Department of Biostatistics, Vanderbilt University Medical Center, Nashville, TN, USA; Department of Molecular Neurogenetics, Center for Molecular Neurobiology, ZMNH, University Medical Center Hamburg-Eppendorf, Hamburg, Germany; Department of Pediatrics, University of Groningen, University Medical Center Groningen, Hanzeplein 1, 9700 RB Groningen, The Netherlands; Department of Microbiology, Genetics, and Immunology, College of Osteopathic Medicine, Michigan State University, East Lansing, MI, United States; Division of Genetic Medicine and Clinical Pharmacology, Department of Medicine, Vanderbilt University Medical Center, Nashville, TN, USA

**Author notes:** Correspondence (E.P.S.), (V.M.R.R.), (J.P.B.).

## Abstract

*Staphylococcus aureus* is a leading cause of mortality. Although considered an extracellular pathogen, *S. aureus* establishes an intracellular reservoir in macrophages poorly accessible to antibiotics. Bacterial and host factors regulating this reservoir remain unknown. Two-component signal transduction systems (TCSs) are regulatory networks enabling *S. aureus* to adapt to the host. Reporter constructs for 15 *S. aureus* TCSs were engineered to identify systems activated during infection. An arrayed, genome-wide CRISPR-Cas9 screen combining robotics, high-content imaging, and machine learning was developed to simultaneously identify macrophage factors that control intracellular burden and trigger bacterial TCS activation. This screen uncovered established immune effectors and genes not previously associated with host defense. Genetic inactivation of identified host factors in mice increased susceptibility to *S. aureus*, demonstrating the ability of this strategy to discover new antibacterial factors. These findings define intracellular bacterial stress responses and macrophage factors restricting *S. aureus*, advancing our understanding of host-pathogen interactions.

## INTRODUCTION

*Staphylococcus aureus* is a leading cause of bacterial morbidity and mortality worldwide, responsible for a wide range of hospital- and community-acquired infections^1^. This success as a pathogen is driven by its ability to infect virtually any body site. Underlying this versatility is its capacity to sense and respond to diverse environments through a vast array of regulatory networks and virulence factors that support both commensal and pathogenic lifestyles^2–5^. Although *S. aureus* is predominantly an extracellular pathogen, it can also establish an intracellular niche within phagocytes, expanding its adaptability^6,7^. *S. aureus* can establish intracellular reservoirs in several human tissues and cell types, including macrophages^8^. This intracellular reservoir has been observed across multiple infection models, including systemic infections and osteomyelitis^9–11^. During bloodstream infection in mice, macrophages in the liver take up the majority of invading bacteria^10^. While many of these bacteria are killed by macrophages, a subset of staphylococci can resist the killing mechanisms of the phagolysosome and replicate intracellularly^10,12–15^. *S. aureus* can then escape liver macrophages and become engulfed by peritoneal macrophages, thus enabling bacteria to persist and disseminate^11^. The intracellular niche of *S. aureus* within macrophages also contributes to treatment failure, as this environment induces antibiotic tolerance and provides a barrier to antibiotic access^10,16–18^. Thus, the molecular mechanisms that allow *S. aureus* to sense and adapt to the hostile intracellular environment of the macrophage are important targets for antibacterial defense and potential therapeutics.

In bacteria, the number of signal transduction systems is generally correlated with genome size and the range of environmental challenges bacteria encounter^19^. Among these signal transduction systems, two-component systems (TCSs) typically consist of a histidine kinase (HK) that responds to extracellular stimuli and transfers a signal to a response regulator (RR) that mediates downstream gene expression^20^. The core genome of *S. aureus* encodes 16 TCSs, some of which play roles in metabolism, antibiotic resistance, biofilm formation, virulence, and quorum sensing^20^. Although the regulons of many TCSs have been characterized under different conditions, the activating signals for most TCSs remain unknown^20,21^. Macrophages control intracellular pathogens through various immune defense mechanisms, which in turn trigger stress signals in the pathogen. These antimicrobial factors include the production of reactive oxygen species (ROS), reactive nitrogen species (RNS), hydrolytic enzymes, phagosome acidification, antimicrobial peptides, nutrient starvation or intoxication, autophagy, and cell death^22–24^. However, given the broad antimicrobial activity of macrophages and their ability to respond to numerous infectious threats, it is likely that additional, as-yet-unidentified antimicrobial strategies exist and remain uncharacterized. In turn, given the ability of *S. aureus* to persist in macrophages, it is likely that some of these uncharacterized macrophage factors induce *S. aureus* TCS signaling, enabling the bacteria to respond to host-imposed stress. Which of the 16 *S. aureus* TCSs are activated within macrophages and how they respond to macrophage-derived factors is unknown. The increased recognition of the role of the intracellular reservoir of *S. aureus* in antibiotic treatment failure highlights the need to understand how both bacterial and host factors influence the outcome of intramacrophagic infection. Further, identification of the full repertoire of macrophage genes that control *S. aureus* replication will also inform future efforts to develop host-targeted therapeutics to treat infectious diseases.

The use of clustered regularly interspaced short palindromic repeats (CRISPR) technology has accelerated the field of functional genomics by facilitating high-throughput genetic screening. Genome-wide CRISPR-Cas9 knockout screens have been widely used to identify host factors in macrophages that influence infection with pathogens such as *Salmonella* Typhimurium, *Mycobacterium spp., Chlamydia trachomatis*, *Listeria monocytogenes*, and *Legionella pneumophila*^25–31^. However, most of these studies rely on bulk phenotypic readouts, which limit the ability to resolve the spatial and cellular heterogeneity essential for a better understanding of host-pathogen interactions. Advances in high-content imaging techniques can overcome these limitations by enabling quantitative, single-cell analysis during bacterial infections^32–37^. Here, we leveraged both CRISPR/Cas9 technology and high-content imaging to better understand the intracellular lifestyle of *S. aureus* in macrophages.

In this study, we employed state-of-the-art live imaging to uncover the *S. aureus* TCSs that are activated in response to macrophage-imposed stress during infection and an unbiased, imaging-based CRISPR screen to identify innate immune factors that control *S. aureus* replication. These experiments revealed that seven TCSs are activated in murine macrophages, including LytRS and WalRK, two systems associated with cell wall stress that we also found are activated *in vivo* in a murine skin infection model. Using an arrayed genome-wide CRISPR screen in combination with high-content imaging, host gene products that trigger TCS activation were discovered. In particular, *Aven*, an apoptosis inhibitor, was required for maximal WalRK activation during macrophage infection. The CRISPR screen also revealed macrophage factors required for controlling intracellular *S. aureus* burden in macrophages, including factors known to be associated with *S. aureus* infections in humans such as *Ncf2*^38–42^, as well as factors with no prior association with infection biology such as *Pxmp4* and *Kif21b*. Moreover, mice deficient in *Pxmp4*, *Kif21b*, or *Ncf2* were more susceptible to *S. aureus* infection, underscoring the power of this screening strategy to identify new macrophage genes important for host-pathogen interactions. Finally, *Kif21b*-deficient macrophages show impaired cell migration and mobility, providing a potential mechanistic explanation for how *Kif21b* contributes to the macrophage response against *S. aureus*. Together, our studies quantitatively characterized interactions between *S. aureus* and macrophages during infection. We identified the regulatory networks *S. aureus* uses to sense the intracellular environment, the macrophage factors that activate these networks, and dozens of previously uncharacterized macrophage factors required to control bacterial replication. Collectively, these findings expand our understanding of the processes employed by macrophages to protect against infection.

## RESULTS

### Engineering of *S. aureus* reporter strains for monitoring activation of two-component signal transduction systems

To identify the *S. aureus* TCSs that are activated during intracellular infection of macrophages, we developed a suite of TCS bioreporter strains. Achieving TCS reporter specificity is challenging because cross-regulation between signaling systems can lead to overlapping transcriptional responses^21^. In *S. aureus*, this challenge was circumvented by reviewing transcriptomic and proteomic studies which identified specific promoters activated exclusively by each individual TCS, with the exception of VraRS^21^. To interrogate TCS activation during macrophage infection, we created a suite of transcriptional reporter strains, each using a TCS-specific promoter to drive expression of green fluorescent protein (GFP) (Figure 1A). A control strain was constructed that encodes a promoterless GFP (*P*_neg_*GFP*). All reporter strains also express mCherry under the constitutive *sarA* promoter^43^. To validate these strains, activation of reporters for which activators are known was tested and compared to a vehicle control (Figure S1A-H). LytRS responds to antimicrobial peptides and regulates the *lrgAB* operon, affecting murein hydrolase activity and autolysis^44–47^. To test the LytRS reporter strain *in vitro*, VU0120205 (VU205), a compound that triggers cell envelope stress, was used^48,49^. Expression of *lrgA* was strongly induced following treatment with VU205 in WT *S. aureus*, while this induction was abrogated in the *lytS*::Tn mutant (Figure S1A-B). HssRS detects heme and activates *hrtA* expression to counteract heme toxicity^50^. The addition of hemin to the *hrtA* reporter strain increased expression compared with the vehicle control (Figure S1C-D). PhoPR contributes to *S. aureus* adaptation to phosphate starvation^51^. The expression of *pstS*, which encodes a subunit of a P_i_ transporter, was strongly induced in phosphate-limited conditions (Figure S1E-F). Finally, AgrAC is activated in a low-glucose environment and regulates the expression of several virulence factors by inducing *psmβ1*^52^. In a low-glucose environment, the reporter strain (*P_psmβ1_*GFP) showed increased GFP expression compared with the promoterless control (*P*_neg_GFP) (Figure S1G-H). These data support the conclusion that the reporter library enables readout of activation of each *S. aureus* TCS, providing a powerful suite of tools for using *S. aureus* as a biosensor of environmental stressors encountered during staphylococcal infection.

**Figure 1:**
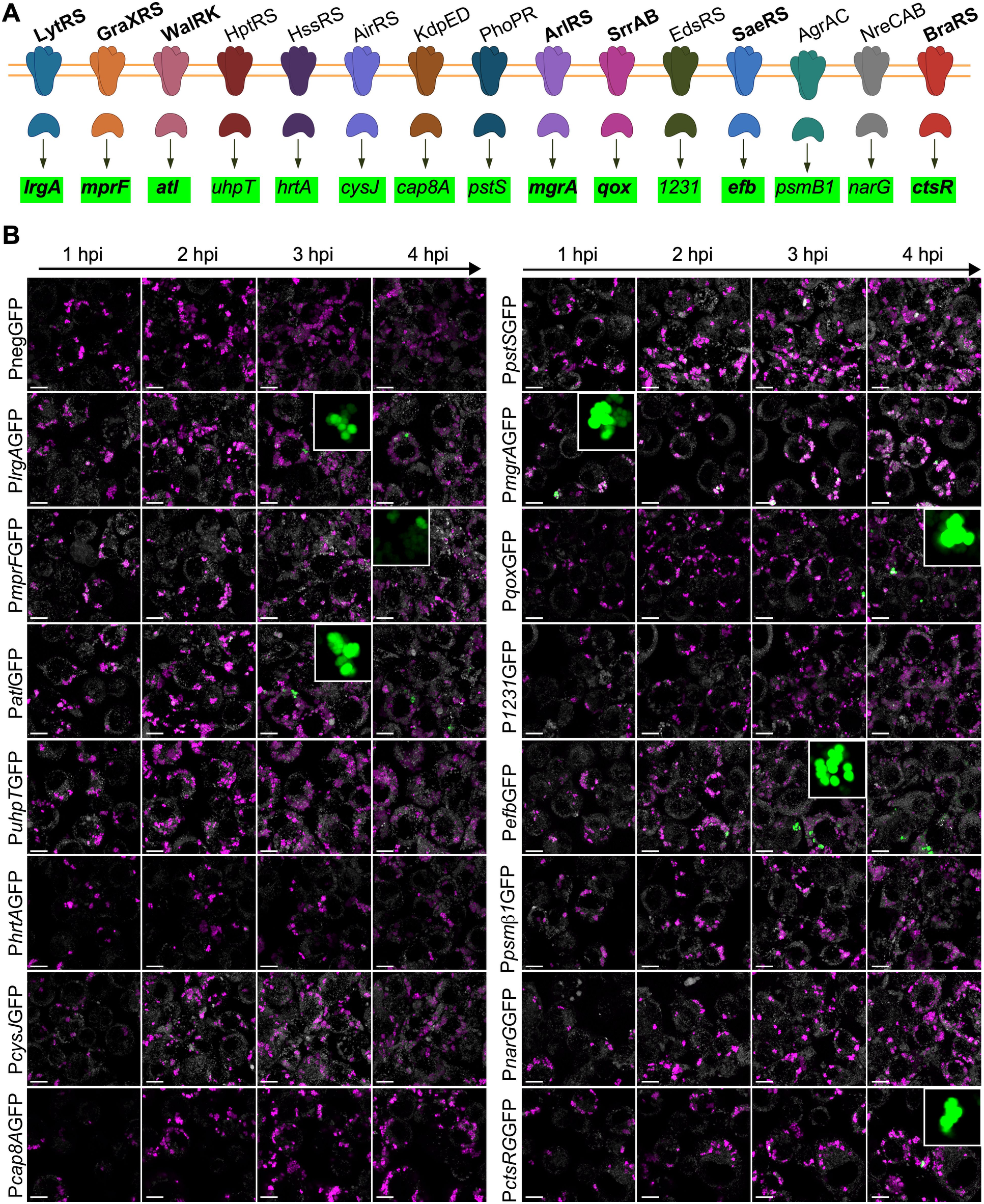
*S. aureus* two-component signaling systems activated in macrophages. (A) Schematic of TCS reporter strains developed in *S. aureus*. Promoters for the genes in the green boxes drive GFP expression, and the cognate TCS controlling the expression of these promoters is shown. TCSs activated within macrophages are shown in bold. (B) Immortalized bone marrow-derived macrophages (iBMDMs) were infected with *S. aureus* at an MOI of 10 and imaged live at approximately 1, 2, 3, and 4 hpi. *S. aureus* constitutively expresses mCherry (magenta) and carries a plasmid encoding GFP downstream of the promoter of interest (green). Macrophages were stained with CellMask Deep Red (gray). A strain carrying promoterless GFP (P_neg_GFP) was used as a negative control. Strains with active reporter activity are shown in the insert at a time point at which a significant GFP signal above background was observed. Scale bar equals 10 µm.

### Identification of *S. aureus* TCSs activated within macrophages and in a skin infection model

In response to host-imposed stress, bacterial TCSs regulate many bacterial genes at the host-pathogen interface to establish infection^20^. However, the complete array of TCSs activated during macrophage infection remains uncharacterized. To interrogate the host-imposed stress experienced by *S. aureus* within macrophages, TCS reporter strains were tested in murine immortalized bone marrow-derived macrophages (iBMDMs). iBMDMs were infected with *S. aureus* strains constitutively expressing mCherry and harboring one of the 15 TCS-activation reporter vectors. Live infected cells were imaged over 4 hours. Compared with the control *S. aureus* strain, seven promoters from target genes in the reporter strains showed increased GFP expression in macrophages, indicating TCS activation. The seven TCSs activated in the conditions tested were LytRS (*P_lrgA_GFP*), GraXRS (*P_mprF_GFP*), WalRK (*P_atl_GFP*), ArlRS (*P_mgrA_GFP*), SrrAB (*P_qox_GFP*), SaeRS (*P_efb_GFP*), and BraRS (*P_ctsR_GFP*) (Figure 1B). These data indicate that *S. aureus* senses a wide range of signals in macrophages and responds through the activation of multiple TCSs. The kinetics of reporter activation varied among strains, with some strains showing activation earlier than others, suggesting that *S. aureus* encounters distinct stressors during the progression of macrophage infection.

After identifying TCS activation in an *in vitro* infection model, two reporter strains were selected to further investigate TCS response to host-imposed stress in an *in vivo* skin infection model. We prioritized LytRS and WalRK TCSs for these experiments because they have known roles in regulating genes involved in cell wall metabolism, yet the host-derived signals that activate these TCSs are unknown^20^. The skin on the ears of C57BL/6J mice was perturbed by tape-stripping and then inoculated with the *P*_neg_*GFP*, *P_lrgA_GFP*, or *P_atl_GFP* reporter strains. After 24 hours, the ears were imaged using two-photon excitation microscopy. Compared with the *P*_neg_*GFP* strain, the reporter strains for LytRS (*P_lrgA_GFP*) and WalRK (*P_atl_GFP*) showed increased GFP expression (Figure 2A-B, Video S1-S3). Together, these data suggest that *S. aureus* responds to a variety of signals during murine infection, including cell wall damage, through the activation of LytRS and WalRK.

**Figure 2:**
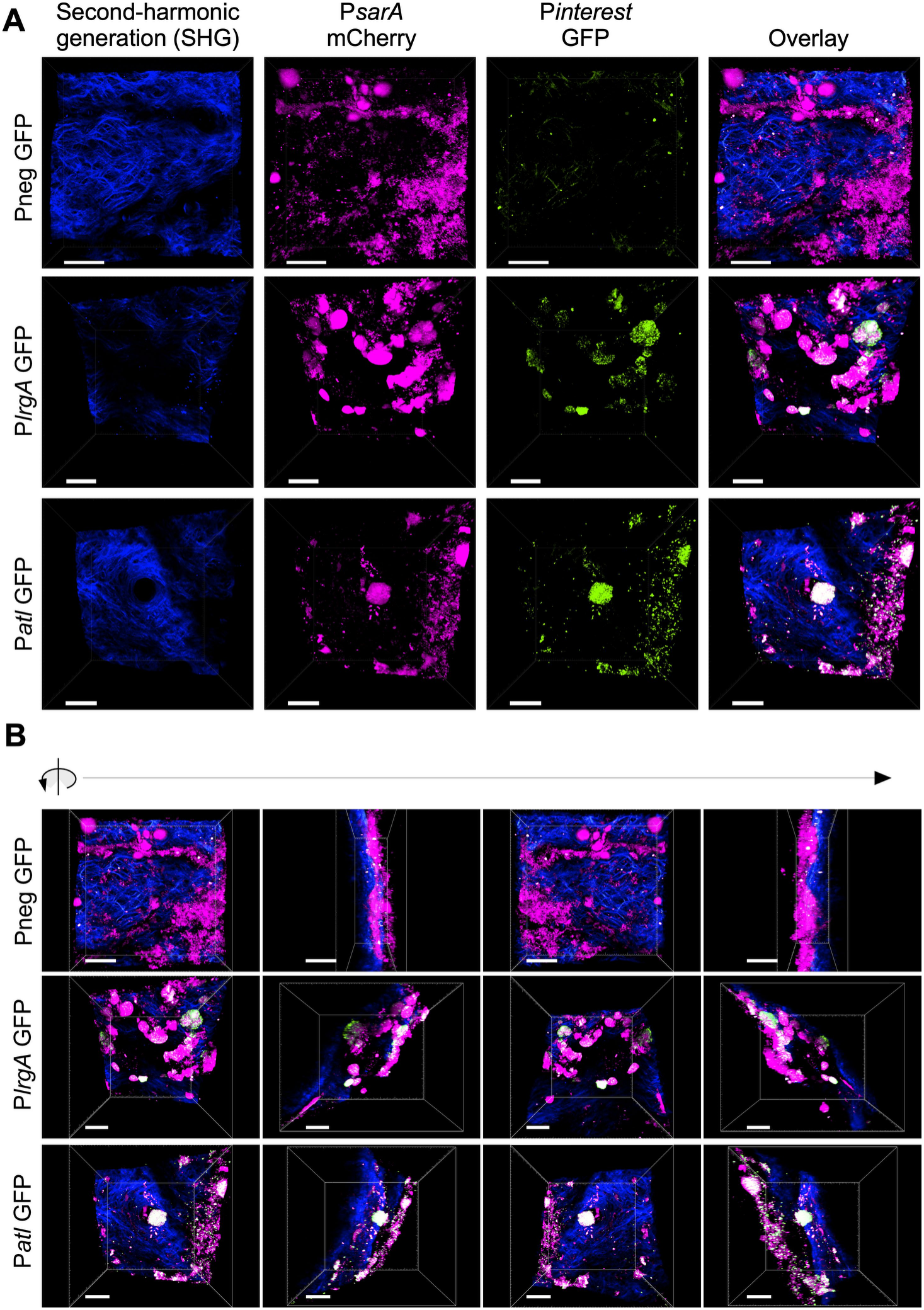
LytRS and WalRK are activated *in vivo* in a skin infection model. Two-photon excitation microscopy was used to visualize *S. aureus* skin infection of the murine outer ear 24 hpi. Collagen is visualized by second-harmonic generation (SHG) and displayed in blue. *S. aureus* expresses mCherry constitutively (magenta) and carries a plasmid encoding GFP downstream of the promoters of interest (P*interest* green). Scale bars represent 50 µm. (A) Representative view of the region of interest showing individual channels and overlay. (B) Rotational views of the 3D reconstruction of the imaged ROI. Images are representative of mice infected in two independent experiments with a total of 9-19 ROIs per strain.

### Identification of macrophage genes that trigger *S. aureus* LytRS and WalRK signaling

To systematically identify macrophage factors that activate TCSs, as well as mediate innate immune control of *S. aureus*, we performed an arrayed murine genome-wide CRISPR-Cas9 knockout screen leveraging robotics and high-content microscopy (Figure 3A-3C). This screen was designed to simultaneously identify: (1) host factors that modulate activation of LytRS and WalRK and (2) host factors that mediate control of the intracellular burden of *S. aureus* with single-cell resolution. Immortalized BMDMs expressing Cas9 were transduced with the Sanger Mouse Whole Genome CRISPR Lentiviral Library using robotic liquid handlers and a high-throughput imaging system. The arrayed lentiviral CRISPR library comprises two gRNA clones per murine protein-coding gene organized across 118 384-well plates with one clone per well. The gRNAs were designed to preferentially target the 5’ portion of the coding sequence while minimizing predicted off-target activity and avoiding common genetic variations or expression from alternative start codons. After antibiotic selection for gene-edited macrophages, the cells were expanded to duplicate plates and independently infected with the LytRS and WalRK reporter strains, resulting in a total of 236 384-well plates. Each plate had 8 wells with scrambled gRNA used for controls: 3 wells were infected with the WT TCS strain (infection control), 3 wells with a histidine kinase mutant, *lytS*::Tn harboring the reporter construct (TCS control, Figure S1A), and 2 wells were left uninfected (macrophage fitness control). Cells were also stained with CellMask (membrane labeling dye) and imaged at 7 hours post-infection (hpi) to visualize constitutive mCherry signal, TCS-responsive GFP signal, and CellMask macrophage signal. Three fields of view were imaged per well, resulting in ∼816,000 microscopy images (236 plates × 384 wells × 3 sites x 3 channels).

**Figure 3:**
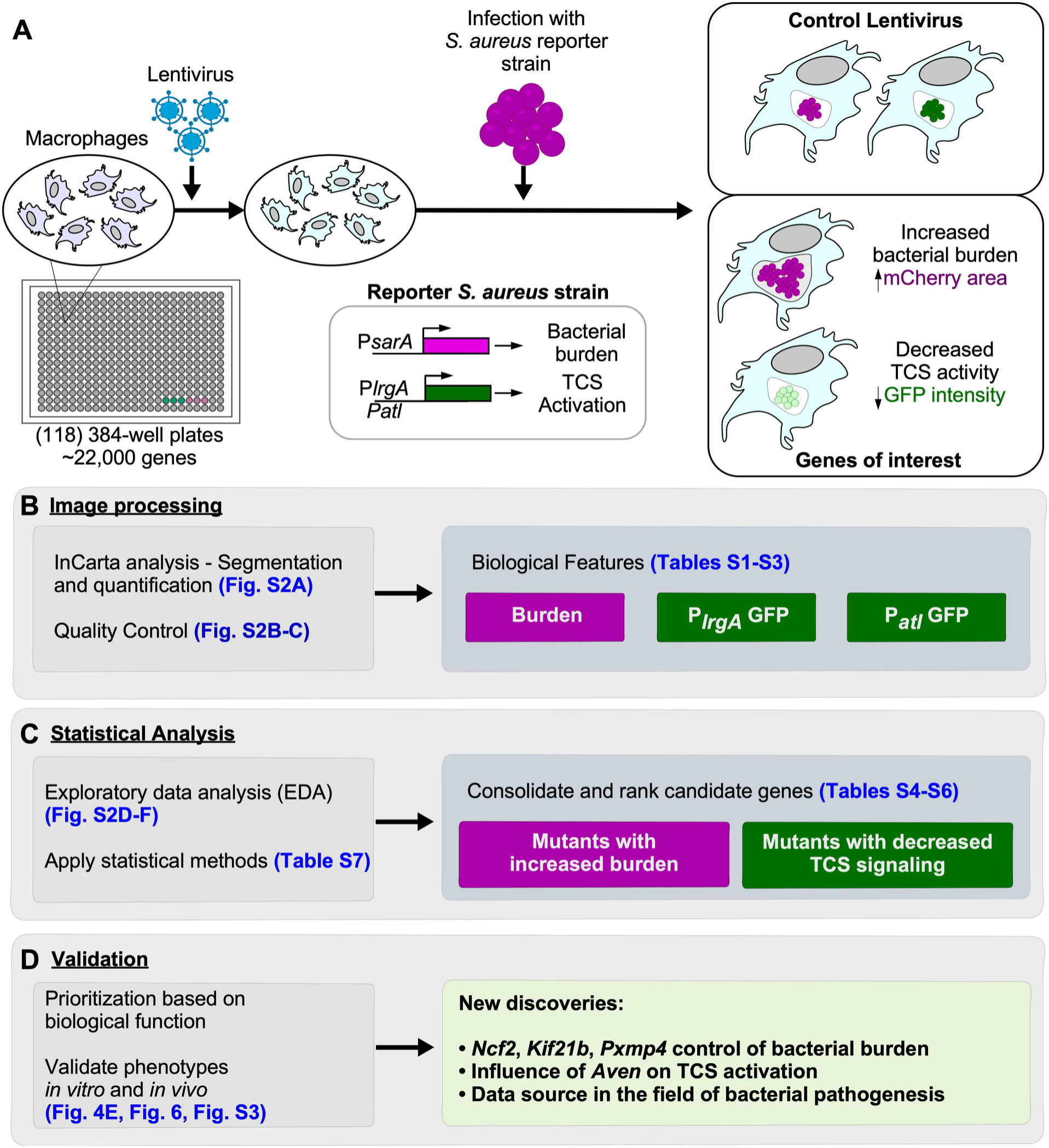
A genome-wide CRISPR screen coupled with high-content imaging to study macrophage–*S. aureus* interactions. (A) Schematic of macrophage mutagenesis using the arrayed lentiviral library. (B-D) Pipeline for image processing and candidate gene identification.

To automate the identification of macrophage and bacterial signals, INCarta software models were trained to achieve robust per-cell segmentation in each well of our arrayed library (Figure S2A). Masks around the macrophages were generated to quantify intracellular area and intensity of mCherry and GFP on a per-cell basis (data for all genes, Tables S1-S3). 34.4% of the macrophages in the screen were infected with *S. aureus*, of which 22.1% had TCS activation (Figure S2C). A statistical framework was developed to identify candidate genes (Figure 3C), with a focus on identifying mutants with increased burden and mutants with decreased TCS signaling. Some wells showed reduced macrophage cell counts, as expected for genes that may be critical to macrophage growth or survival. However, there was no direct correlation between reduced macrophage count and increased intracellular burden (Figure S2F). Images with fewer than 50 macrophages were excluded from downstream analysis as these could represent essential genes in the macrophage (Figure S2B). All controls behaved as expected in both TCS strains: macrophages infected with WT P*_lrgA_* or WT P*_atl_* and carrying a negative-control (non-targetting) gRNA showed reporter signal at levels comparable to most of the library screened, and infection with *lytS*::Tn P*_lrgA_ S. aureus* showed reduced GFP intensity (Figure S2D-E).

Completion of this screen identified host genes whose disruption significantly increased or decreased LytRS activation, as measured by GFP-normalized intensity. Our orthogonal statistical approaches to determine host genes involved in signals inducing bacterial TCS activation identified 23 genes with the strongest phenotype (Figure 4A, Table S4). These hits were characterized by decreased GFP signal, indicative of reduced LytRS activation. Of those, 10 genes with known biological functions but unappreciated roles in *S. aureus* infection are highlighted. The CRISPR screen results for these 10 genes show *z*-scores of -1.5 or lower (Figure 4B). These include *Cln8*, a transmembrane protein in the endoplasmic reticulum (ER) that regulates lysosome biogenesis; *Asgr1*, a transmembrane protein with known roles in endocytosis and in the degradation of glycoproteins; and *Dyrk2*, a kinase that regulates many physiological processes, including apoptosis^53–55^.

**Figure 4:**
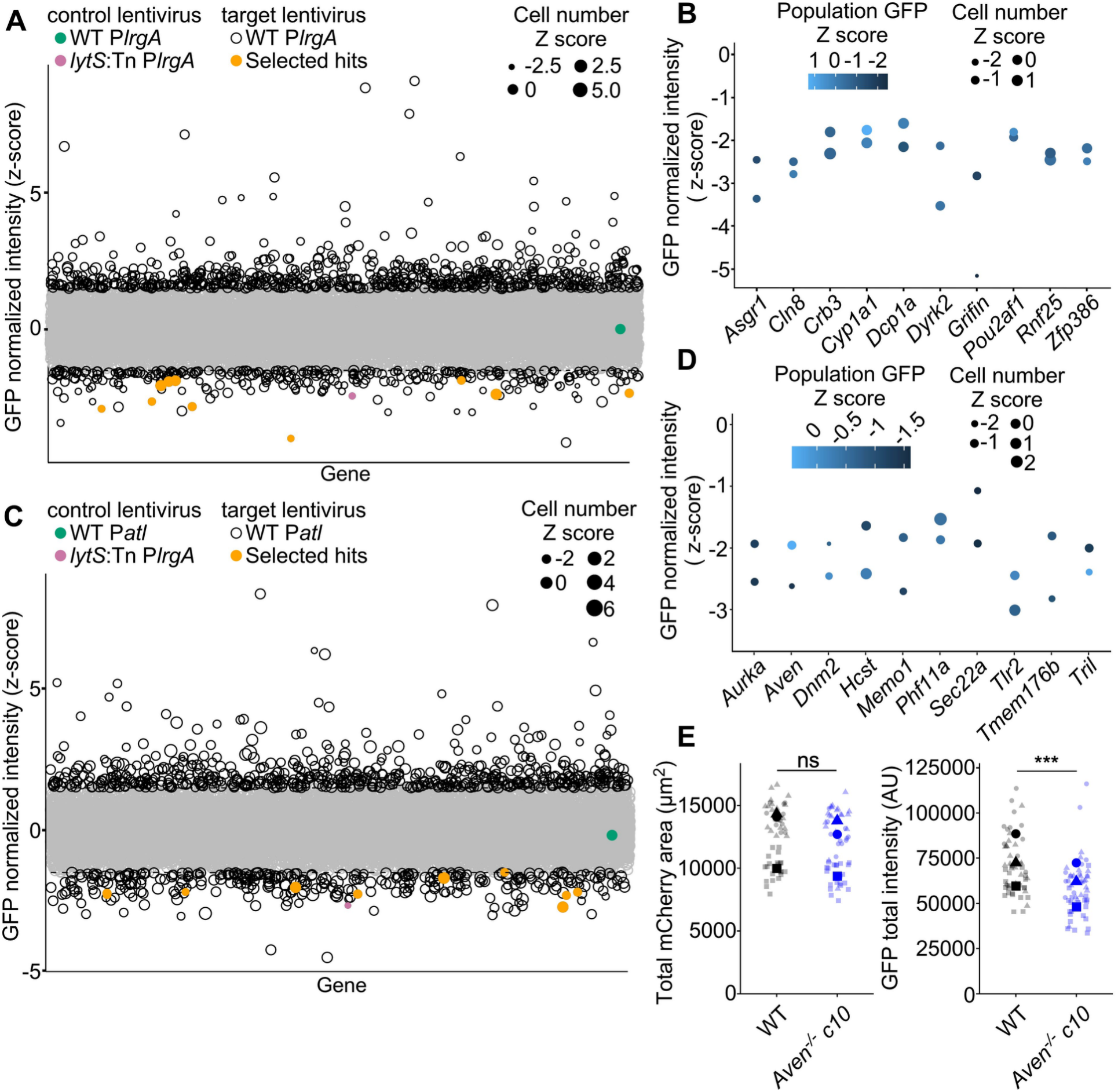
Macrophage gene products alter LytRS and WalRK TCS activation. (A, C) Distribution of GFP-normalized fluorescence intensity (GFP intensity/GFP area) across all CRISPR mutant cell populations. The mean GFP value across all cells for each targeted gene was converted to a z-score relative to all gene targets in the screen (y-axis). The size of the circles represents the z-score value for the number of cells across all images per targeted gene. Macrophages transduced with a non-target control lentivirus are presented in teal for WT P*lrgA*GFP or WT P*atl*GFP infection, and in pink for *lytS*::Tn P*lrgA* infection. Macrophages transduced with the lentiviral library are open circles in gray for non-significant GFP-intensity *z*-score, in black for significant GFP-intensity *z*-score, and orange for genes that are highlighted on B and D. (A) Significance is set at ± 1.5 *z*-score. (C) Significance is set at ± 1.5 *z*-score. (B,D) Similar to A and C, but mean values were calculated across cells per gRNA, resulting in 2 z-scores per target gene. The z-scores for the GFP-normalized intensities are shown for 10 genes whose disruption decreased (B) P*lrgA*GFP (LytRS-responsive) or (D) P*atl*GFP (WalRK-responsive) reporter activity. The blue gradient represents the z-score of the total GFP-normalized intensity in the whole field of view, without considering macrophage segmentation. The size of the circles represents the z-score value based on number of cells across all images per gRNA. (E) Total mCherry area and GFP intensity were calculated for WT and *Aven*^-/-^ c10 (clone 10) iBMDMs. The shape of the symbol represents independent experiments. Small symbols represent data from each ROI sampled, and large symbols indicate the mean across ROIs for each experiment. Statistical analysis is performed using a two-sided Wilcoxon rank-sum test comparing *Aven*^-/-^ to WT control. (\**P* < 0.05, \*\**P* < 0.01, \*\*\**P* < 0.001, \*\*\*\**P* < 0.0001, ns = not significant.)

Similarly, inactivation of multiple genes resulted in either increased or decreased GFP-normalized intensity for the WalRK reporter. Since WalRK is essential, the *lytS::Tn* control was utilized in this screen. Based on our statistical analysis, 27 genes show the strongest phenotypes (Figure 4C, Table S5). Highlighted are 10 representative genes with *z*-scores of -1.5 or lower (Figure 4D). These include *Tril*, which encodes a Toll-like receptor (TLR) interacting partner that can enhance signaling to promote the production of many immune effectors^56^. Additionally, two genes involved in membrane trafficking were among those that affect WalRK TCS activation. These included *Dmn2*, which encodes Dynamin 2, a GTPase involved in endocytosis and other membrane trafficking pathways, and *Sec22a*, which encodes a vesicle-trafficking SNARE protein implicated in ER-Golgi membrane transport^57–59^.

Another gene product whose disruption results in decreased WalRK TCS activation is AVEN, a protein that inhibits apoptosis^60^ (Figure 4D). Since macrophage death programs can shape the intracellular inflammatory state, AVEN could modulate signals sensed by bacterial TCS, potentially including those that affect bacterial cell walls. Despite its role in inhibiting apoptosis, the role of AVEN in antibacterial responses remains unclear and AVEN was thus prioritized. To validate the results from the CRISPR screen, *Aven*-deficient iBMDMs were generated with an *Aven*-targeting gRNA and CRISPR-Cas9, and single clones were expanded. Sequence validation of this cell line confirmed mutation of both alleles (Figure S3A). Infection of *Aven*-deficient iBMDMs (*Aven*^-/-^) resulted in equal bacterial burden, as measured by the area of the constitutive mCherry signal. However, *Aven*^-/-^ iBMDMs showed reduced GFP intensity compared to WT iBMDMs (Figure 4E). Together, these data identify a previously unrecognized set of macrophage genes required to activate two independent *S. aureus* cell envelope stress response systems. These findings provide a valuable framework and resource for the field to uncover mechanisms by which macrophages damage the cell wall of intracellular bacteria.

### Discovery of macrophage genes that control *S. aureus* replication

To identify host factors that mediate control of intracellular *S. aureus*, the area of constitutive mCherry within macrophage masks was measured as a proxy for bacterial burden. Our stringent analysis pipeline identified 43 genes whose disruption increased intracellular bacterial burden (Table S6, Figure 5A). Of those, 19 genes with known biological functions but unappreciated roles in *S. aureus* infection were selected for further validation (Figure 5B). This follow-up screen included two gRNAs targeting regions of the coding sequence distinct from those in the whole-genome screen. To validate the impact of loss of each gene on intracellular bacterial burden, a kinetic assay was designed to measure *S. aureus* burden over time. Disruption of each of the 19 genes recapitulated the screen phenotype, as measured by an increase in the mCherry signal area under the curve (AUC) from 1 hpi to 7 hpi compared to the scrambled control gRNA (Figure 5C), further validating the results from the whole-genome screen. These validated genes encode proteins with diverse cellular functions, suggesting that multiple macrophage pathways are essential for controlling the intracellular reservoir of *S. aureus*.

**Figure 5:**
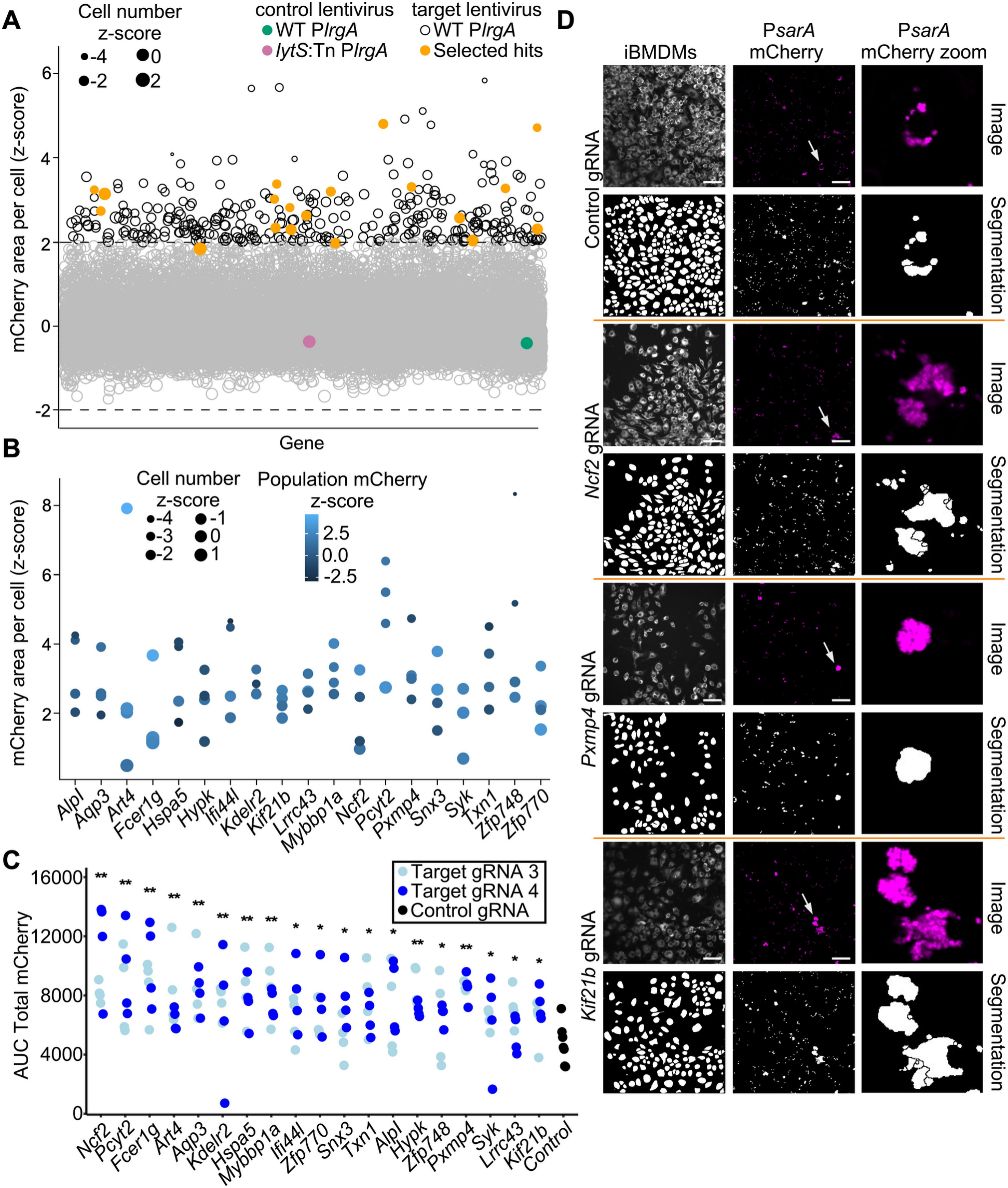
Macrophage gene products alter *S. aureus* bacterial burden. (A) Distribution of mCherry area across all CRISPR mutant cell populations. The mean mCherry area across all cells for each targeted gene was converted to a z-score relative to all gene targets in the screen (y-axis). The size of the circles represents the z-score value for the number of cells per gene. (A) Macrophages transduced with a non-target control lentivirus are presented in teal for WT P*lrgA* or WT P*atl* infection and in pink for *lytS*::Tn P*lrgA* infection. Macrophages transduced with the lentiviral library are open circles in gray for non-significant *z*-score, in black for significant *z*-score, and orange for genes that are highlighted on B. (A) Significance is set at ± 2 *z*-score. (B) Similar to A, but mean values were calculated across cells per gRNAs, resulting in 2 z-scores per target gene shown for 19 genes whose disruption increased mCherry area. The blue gradient represents the z-score of the total mCherry area within the ROIs, excluding macrophage segmentation. (C) Two new, independent gRNAs (gRNA 3 and gRNA 4) targeting 19 genes were designed. Cumulative area under the curve was computed by the trapezoid rule on the baseline-subtracted (1 hpi) total mCherry area, from 1 to 7 hpi, per well, 8 wells per gene and scrambled gRNA controls. For each gene, all wells targeting that gene were compared to the pooled control wells by two-sided Wilcoxon rank-sum test, with Benjamini–Hochberg correction across genes. *P < 0.05, **P < 0.01, ***P < 0.001, ****P < 0.0001, ns = not significant. (D) Representative images from the CRISPR screen are shown for wells with *Ncf2-*, *Pxmp4-*, and *Kif21b*-targeting gRNAs. iBMDMs are shown in gray and constitutive bacterial mCherry in magenta. Scale bar equals 50 µm. Below each microscopy image is the segmentation mask created using INCarta.

Confidence in the robustness of the CRISPR screen was strengthened by the identification of multiple genes functioning within shared signaling pathways or cellular processes. For example, *Fcer1g* and *Syk* encode proteins that interact during immune signaling^61,62^. FcεR1γ acts as an ITAM-containing adaptor downstream of multiple Fc receptors. Phosphorylation of its ITAM domain recruits and activates SYK, initiating downstream pathways that support immune effector functions^62^. In neutrophils, SYK is also required for host defense against *S. aureus*^63^. Additional genes required for optimal control of the intracellular burden of *S. aureus* included *Hspa5* (also called *BiP*), *Kdelr2*, and *Snx3*. HSPA5 is an ER-luminal chaperone with a C-terminal KDEL retrieval sequence, and KDELR2 is a KDEL-receptor that recognizes KDEL-containing ER proteins, suggesting they could act in a shared ER-retrieval pathway important for immune defense against *S. aureus* infection^64^. *Snx3* encodes an endosomal sorting protein that supports transport of selected cargo from endosomes towards the Golgi and has been implicated in promoting maturation of bacteria-containing phagosomes^65,66^. *Txn1* encodes thioredoxin-1 (TXN1) and was also required for optimal control of *S. aureus* in the CRISPR screen. Thioredoxin-1 is a cytosolic thiol oxidoreductase that maintains cellular redox homeostasis, although its role in *S. aureus* defense has not yet been characterized^67,68^.

*Ncf2*, *Pxmp4*, and *Kif21b* were selected for additional investigation because mutants in each of these three genes exhibited an increased bacterial burden phenotype in the CRISPR screen and their gene products participate in biological functions with the potential to influence core macrophage antimicrobial activity. Representative images from the CRISPR screen and the corresponding signal segmentations are shown (Figure 5D). These genes represent mechanistically distinct pathways that could contribute to the restriction of intracellular *S. aureus,* as is the case for *Ncf2* which encodes a component of the leukocyte (NOX2) NADPH oxidase complex required for superoxide production^69^. *Pxmp4* encodes a predicted peroxisomal membrane protein^70^, which could affect peroxisomal homeostasis. *Kif21b* encodes a member of the kinesin superfamily involved in the intracellular transport of membranous organelles^71^, which could affect macrophage organelle trafficking. Although the mechanism by which *Ncf2* controls *S. aureus* intracellular replication has not been interrogated, it is known that the NOX2 NADPH oxidase complex contributes to defense against *S. aureus*^72,73^, while *Pxmp4* and *Kif21b* have no reported contribution to infection biology. These data broaden our understanding of macrophage antibacterial defense, revealing both established and new host factors that restrict intracellular *S. aureus*. By uncovering factors that function within core antimicrobial pathways, these findings provide a framework for understanding conserved macrophage defense mechanisms that may operate across diverse microbial infections.

### *Ncf2*, *Pxmp4*, and *Kif21b* are antibacterial factors in the macrophage required for defense against *S. aureus* infection

Macrophages deficient for *Ncf2*, *Pxmp4*, and *Kif21b* have increased intracellular *S. aureus* (Figure 5D). To further investigate the contribution of these genes during *S. aureus* infection, *in vitro* and *in vivo* infection models were generated using three mouse lines, each deficient in one of these three target genes. Primary bone marrow-derived macrophages (BMDMs) were obtained from WT and mice defective in either *Kib21b*, *Ncf2*, or *Pxmp4*. Infection of mutant primary macrophages deficient for *Ncf2*, *Pxmp4*, and *Kif21b* resulted in increased *S. aureus* burden compared to WT macrophages (Figure 6A). Single-clone mutants for *Ncf2* and *Pxmp4* were generated and sequence-validated in iBMDMs (Figure S3A). Infection of *Ncf2*- and *Pxmp4*-deficient cell lines resulted in a higher bacterial burden than in WT iBMDMs (Figure S3B). These findings emphasize the importance of these three genes as antibacterial factors required by macrophages to control *S. aureus* infection.

**Figure 6:**
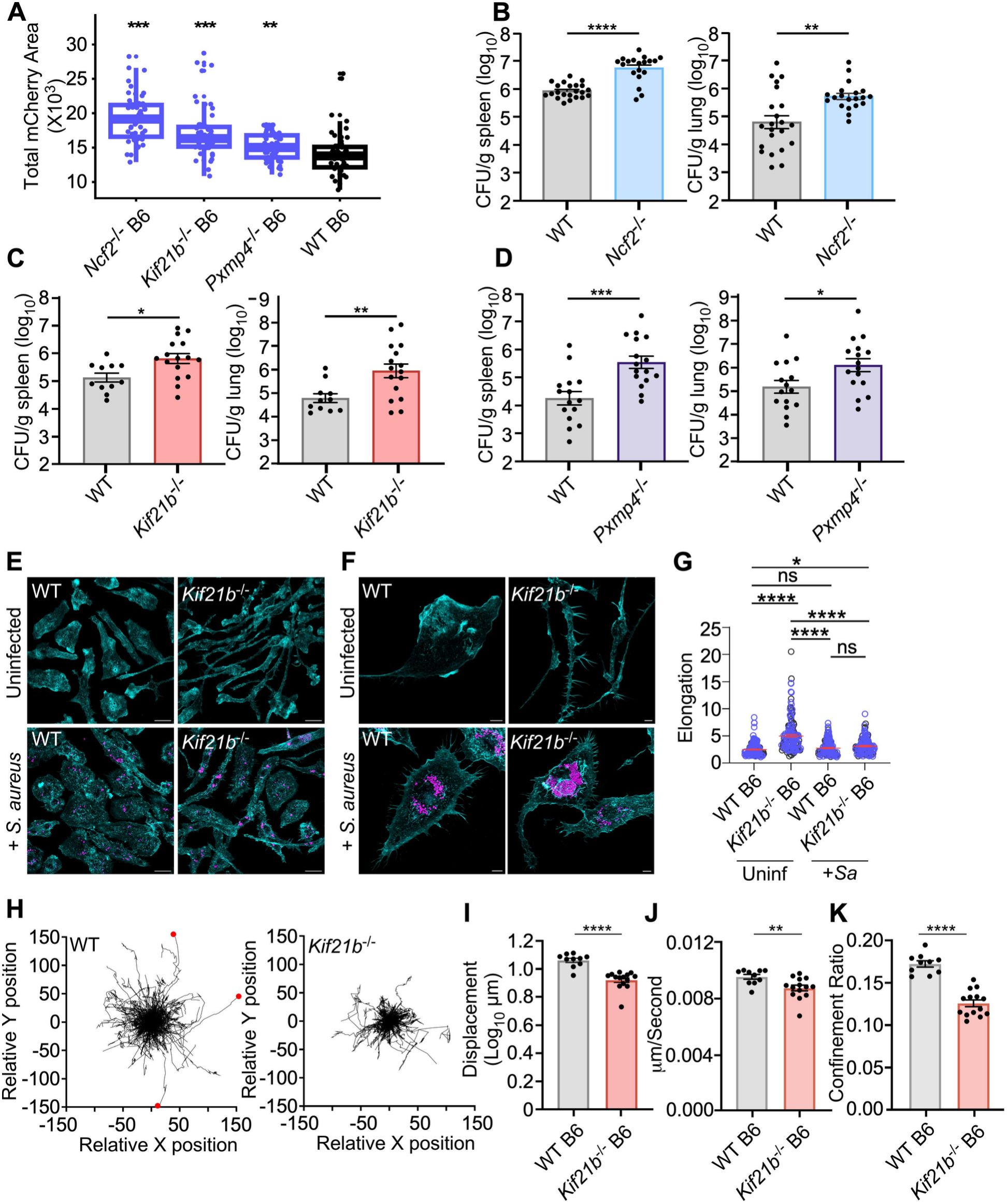
*Ncf2*, *Kif21b*, and *Pxmp4* are necessary for control of *S. aureus*. (A) Total mCherry area at 9 hpi in primary BMDMs from WT B6, *Ncf2-*, *Kif21b-*, or *Pxmp4*-deficient mice (*Ncf2*^-/-^*, Kif21b*^-/-^, *Pxmp4*^-/-^) infected with *S. aureus* at an MOI of 5. Statistical analysis was performed using total mCherry area per well at 9 hpi comparing each knockout genotype with WT B6 by two-sided Wilcoxon rank-sum test with Benjamini–Hochberg correction across genotypes. The unit of analysis is the well: ROI-level values were summed to one value per well before testing. **P < 0.01 and ***P < 0.001 indicate differences between each genotype and WT B6. Individual circles represent data from three independent ROIs per well across 3 independent experiments (B-D) *S. aureus* WT was systemically inoculated in WT or (B) *Ncf2*-, (C) *Kif21b*-, or (D) *Pxmp4*-deficient mice (*Ncf2*^-/-^, *Kif21b*^-/-^, *Pxmp4*^-/-^), and CFUs were recovered at (B) 24 hpi or (C-D) 96 hpi in the spleen and lung. (B-D) Statistical analysis is performed using an unpaired two-sided *t*-test on log_10_-transformed data. *P < 0.05, **P < 0.01, ***P < 0.001. Each circle represents individual mice from 2-3 experiments, and the bar graph is the mean from all mice. (E-G) WT or *Kif21b*^-/-^ BMDMs were infected with *S. aureus* at an MOI of 5. At 7hpi, cells were fixed and stained for F-actin (cyan) and imaged for both F-actin and bacterial constitutive signal using confocal microscopy. Representative images from two independent experiments are shown. (E) Scale bar equals 20 μm. (F) Scale bar equals 5 μm. (G) Quantification from confocal images for the elongation of the cell. Black or blue circles represent cells from two independent experiments. Statistical analysis was performed with one-way ANOVA and Tukey’s multiple comparison test: *P < 0.05, **P < 0.01, ***P < 0.001, ****P < 0.0001, ns = not significant. (H-K) Uninfected WT or *Kif21b*^-/-^ BMDMs were stained with CellBright and imaged every 5 min for 7.5 h. Segmented cells were tracked (see materials and methods). (H) For a representative ROI, each cell path is represented in a rose plot. Red dots represent tracks that exceed the plot axes. Additionally, (I) displacement, (J) speed, and (K) confinement ratio were calculated for all tracked cells in the WT (n=10 ROIs) and *Kif21b*^-/-^ (n=14 ROIs) groups. The mean value for each measurement was calculated for the cells in each ROI, and statistical analysis was performed using an unpaired two-sided *t*-test **P < 0.01 and ****P < 0.0001.

To test whether *Ncf2*, *Pxmp4*, and *Kif21b* contribute to immune defense during infection, C57BL/6J WT mice or mice deficient for each of these genes were infected via retroorbital injection with WT *S. aureus*. Infection of *Ncf2*^-/-^ mice at 24 h post-infection results in increased bacterial burden in the spleen and lung compared with WT mice (Figure 6B). Differences in bacterial burden between *Kif21b*^-/-^ and *Pxmp4*^-/-^ mice and WT mice were observed at later time points during infection. At 96 h, infection of *Kif21b*^-/-^ and *Pxmp4*^-/-^ mice resulted in increased bacterial burden in the spleen and lung compared to WT mice (Figure 6C-D). Together, these results suggest that *Ncf2*, *Pxmp4*, and *Kif21b* contribute to immune defense *in vivo* during systemic *S. aureus* infection and support the ability of our macrophage CRISPR screen to identify host factors required to control bacteria in murine models.

### *Kif21b*-deficient macrophages have abnormal shape and crawling behavior

We next sought to define how one of these newly identified immune defense factors contributes to protection against infection. Given that *Kif21b* has not previously been studied during bacterial infections and has the potential to affect many processes due to its proposed role in cytoskeletal remodeling, further studies were performed in *Kif21b*-deficient macrophages. KIF21B has been studied primarily in neurons, where it binds myosin Va to modulate actin dynamics^74^. However, its role in macrophage physiology has not been explored. To further study the impact of *Kif21b* on the macrophage ability to limit *S. aureus* intracellular growth, infected and uninfected primary BMDMs were fixed and stained for F-actin prior to imaging. *Kif21b*-deficient macrophages show an elongated morphology compared to WT macrophages before infection (Figure 6E-G, S3C-D). Upon infection with *S. aureus*, these differences are absent, and the elongation of WT and *Kif21b*^-/-^ macrophages appears similar (Figure 6E-G). Based on the altered morphology of *Kif21b*-deficient macrophages, live imaging was performed to test the hypothesis that *Kif21b* may affect cytoskeletal rearrangements and movement. Live imaging of WT and *Kif21b*-deficient macrophages revealed differential migration between genotypes (Video S4). This is shown in a rose plot for each cell in a representative field of view and quantified, with *Kif21b*^-/-^ macrophages showing less displacement, slower speed, and decreased confinement ratio (Figure 6H-K, S3E-F). These results support the model that *Kif21b*-deficient macrophages are not equally poised to control *S. aureus* infection due to disruptions in cytoskeletal arrangement and aberrant cell motility.

Together, these findings define a set of seven TCSs in *S. aureus* that are activated within the macrophage environment. Additionally, this study identifies both known and previously unrecognized macrophage factors responsible for TCS activation and intracellular control of *S. aureus* through the coupling of TCS reporter strains to a genome-wide CRISPR screen. Among these, *Ncf2*, *Pxmp4*, *Kif21b*, and *Aven* influence the intracellular reservoir of *S. aureus* and represent potential novel contributors to core antimicrobial pathways in macrophages. More broadly, this screen provides a community resource spanning the entire murine genome in which single gene mutant macrophages can be sorted by their effect on three distinct phenotypes: LytRS activation, WalRK activation, and bacterial restriction. This provides a framework for dissecting how macrophages ultimately succeed or fail to clear intracellular *S. aureus* and can be extrapolated to other infection models that may share similar macrophage defense mechanisms.

## DISCUSSION

Most knowledge of host responses to intracellular bacteria derives from pathogens that are specialized for intracellular replication. These bacteria often use dedicated secretion systems and translocated effectors to remodel the hostile macrophage environment into a permissive replicative niche^75^. By contrast, how *S. aureus* withstands host-imposed stress while establishing an intracellular reservoir, and which antibacterial mechanisms in macrophages restrict this reservoir, remain poorly understood. Here, by integrating fluorescent reporters, CRISPR genome editing, and high-content imaging in an arrayed genome-wide CRISPR screen, we identify the *S. aureus* TCSs that are activated during macrophage infection and systematically define macrophage genes that shape bacterial stress signaling and intracellular burden. These findings identify previously unrecognized host factors that control intracellular *S. aureus* and provide a foundation for a better understanding of how this reservoir is established. Beyond identifying these host factors, our study establishes a framework that captures multiple parameters of the macrophage-pathogen interaction. Unlike conventional pooled screens that rely on fluorescence-based sorting, the arrayed approach described here preserves spatial, cellular, and morphological information.

In bacteria, TCSs enable sensing of the hostile intracellular conditions and activate programs that promote survival. A well-studied example is the PhoPQ TCS in *Salmonella* Typhimurium, which responds to conditions within the intracellular environment and regulates genes necessary for *Salmonella* survival within macrophages^76,77^. We created a comprehensive library of reporter strains representing 15 *S. aureus* TCSs, providing a community resource for future studies to better understand how *S. aureus* senses, responds to, and adapts to diverse environmental conditions through TCS signaling. In *S. aureus*, we uncovered seven TCSs that are activated in the intracellular environment of macrophages. These include GraXRS, which responds to phagolysosomal acidification and supports intracellular replication^78^. Our data also show that WalRK is activated in macrophages. Constitutive WalR activation renders *S. aureus* more susceptible to macrophage-mediated clearance in RAW264.7 cells, highlighting the importance of this system to *S. aureus*-macrophage interactions^79^. In a model of dendritic cell infection, mutations in *S. aureus* WalK that reduce TCS signaling lead to reduced type I IFN induction^80^.

Evidence of cell-envelope-associated TCS responses in macrophages extends beyond WalRK. *S. aureus* infection in primary human monocyte-derived macrophages leads to changes in *lytR* expression, although *lytR* was not required for bacterial survival in these macrophages^81^. Similarly, despite robust activation of the LytRS reporter during macrophage infection, the *lytS*::Tn strain exhibited an intracellular bacterial burden comparable to that of WT *S. aureus*. One possible explanation is functional redundancy among TCS regulons, whereby other regulatory systems compensate for the loss of LytRS by controlling overlapping target genes required for intracellular survival. Other TCSs activated in the macrophage were SaeRS, ArlRS, SrrAB, and BraRS. SaeRS is activated during infection and contributes to impaired macrophage and neutrophil immune function, supporting the finding that SaeRS is active intracellularly^82–84^ (Figure 1B). ArlRS is involved in regulating immune evasion during skin infections and resisting nutritional immunity^85,86^. While many of these TCSs have been implicated in infection, the host-derived signals that activate them remain poorly defined. Identifying these signals will be critical for understanding how *S. aureus* senses the host environment and evades immune control.

To identify host factors that trigger TCS activation, CRISPR genome editing was combined with our reporter strains to enable a high-throughput genetic screen. Pooled CRISPR screens coupled to fluorescence-activated cell sorting have been used to identify antibacterial factors during infection^25,28,29,31^. However, these screens are limited by bacterial heterogeneity, functional complementation between mutants by bystander cells, and the fragility of infected macrophages when separating populations or when loosely associated bacteria are present. Microscopy-based phenotypic analysis can overcome some of these limitations by providing spatial context and enabling direct assessment of bacterial localization and burden. Moreover, robotics and high-throughput imaging allow host-gene perturbations to be analyzed individually in an arrayed format. Integrating these approaches enabled a more resolved analysis of the macrophage-*S. aureus* interaction in this study.

The CRISPR screen identified genes necessary for maximal activation of LytRS and WalRK. LytRS regulates the *lrgAB* operon, thereby affecting murein hydrolase activity and autolysis^44–47^ and remodeling the bacterial cell wall. Macrophages have many factors that can target the bacterial cell wall, including phagosomal acidification, lysozyme cleavage, ROS, RNS, antimicrobial peptides and proteases, among others. Although some candidate genes from the CRISPR screen do not show clear activating signals in isolation, many of their functions can affect antimicrobial factors that target the cell wall. This finding could be due to functional redundancy, in which the bacteria sense multiple signals that result in cell wall damage. However, further work is needed to identify the specific mechanism leading to TCS activation. One clear example is *Cln8*, which is unlikely to directly damage the bacterial cell wall. Instead, its role in trafficking lysosomal enzymes may enhance the degradative capacity of bacteria-containing phagolysosomes^55,87^. For WalRK, a TCS that coordinates cell-wall homeostasis and cell division in *S. aureus*, similar candidate genes were found to be necessary for maximal activation, where the mechanism by which they affect TCS activation may be indirect. For example, two candidate genes, *Dnm2* and *Sec22a,* are involved in membrane trafficking and could affect phagolysosomal maturation during infection, although further work is needed to test this hypothesis^57–59^.

A major strength of the CRISPR screen design is that it enables the simultaneous identification of (1) host genes that regulate TCS activation (both LytRS and WalRK) and of (2) macrophage antibacterial factors, with intracellular burden measured via constitutive mCherry expression. For LytRS and WalRK activation, 23 and 27 candidate genes, respectively, were necessary for maximal TCS activation. Additionally, 43 genes appear to be involved in defense against *S. aureus* macrophage infection (Tables S4-S6). One of the major antibacterial factors found in this study was *Ncf2*, which encodes neutrophil cytosolic factor 2, also known as p67phox. NCF2 (p67phox) is a cytosolic subunit of the leukocyte (NOX2) NADPH oxidase complex and is required for efficient superoxide production^88^. Patients with complete *NCF2* deficiency are at higher risk of *S. aureus* infections^38–40,42^, highlighting that this approach identifies not only genes essential for controlling *S. aureus in vitro*, but also those that have a major impact on human health and survival.

The screen also identified *Pxmp4* and *Kif21b* as novel genes in the macrophage necessary for control of *S. aureus*. PXMP4 is a peroxisome membrane protein whose physiological function remains incompletely understood. It is regulated by PPARα (peroxisome proliferator-activated receptor-a), a transcriptional regulator that promotes fatty acid oxidation and peroxisome proliferation^89^. A recent study demonstrated that bacterial oleate hydratase produces hydroxy fatty acids that activate PPARα and that PPARα-deficient mice had reduced bacteria in a skin/soft tissue infection model, suggesting *S. aureus* can modulate PPARα signaling during macrophage infection^90^. However, whether these effects involved PXMP4 remain unknown. Another PPAR family member, PPARγ, is required for efficient bacterial clearance during *S. aureus* skin infection through its effects on glucose and oxygen availability^91^. Mouse studies have also implicated PXMP4 in hepatic lipid metabolism^70^. Future work should therefore investigate how PXMP4 contributes to the macrophage anti-staphylococcal response, including its potential effects on lipid metabolism, oxidative stress, inflammatory signaling, and macrophage metabolic state.

KIF21B was also identified as a macrophage antibacterial factor. KIF21B (kinesin family member 21B) is a processive motor that accumulates at microtubule plus ends and promotes microtubule pausing^92^. It regulates dendritic branching, morphology, and actin dynamics in neurons^71,74^. In T cells, KIF21B is required for proper formation of the immunological synapse with antigen-presenting cells^93^. In this study, KIF21B-deficient mice and macrophages exhibited increased *S. aureus* burdens. Additionally, uninfected KIF21B-deficient macrophages displayed an elongated morphology and altered migratory behavior. Macrophage activation states are associated with changes in cell morphology, and an elongated shape has been linked to M2-like polarization in some experimental contexts^94^. These findings raise the possibility that KIF21B deficiency alters macrophage polarization or cytoskeletal organization, leaving the cells less prepared to mount an effective antibacterial response. Another potential mechanism by which KIF21B could promote *S. aureus* killing may be through changes in microtubule organization and promotion of phagolysosome maturation. Further work is needed to determine how KIF21B deficiency alters the ability of the macrophage to control *S. aureus*.

Overall, this study offers an expansive view of host-pathogen interactions by characterizing bacterial signaling responses during infection, identifying the host factors that drive these responses, uncovering previously unrecognized host factors that restrict intracellular growth, and providing mechanistic insight into the function of one such factor. Additionally, this provides a resource of unprecedented value for advancing the field’s understanding of host-pathogen interactions during staphylococcal infection by leveraging innovative technologies. These findings provide insights into the development of the intracellular reservoir of *S. aureus* that evades the effects of antimicrobial treatments, including antibiotics. Future studies defining the mechanisms by which these newly identified factors regulate innate immune responses to *S. aureus* or other microbial infections may reveal new opportunities for host-directed therapeutic intervention.

## LIMITATIONS OF THE STUDY

This study identifies macrophage factors that regulate intracellular *S. aureus* burden and bacterial stress signaling, but several limitations remain. Although the CRISPR screen identified host genes required for control of *S. aureus* or TCS activation, these phenotypes do not distinguish direct antibacterial functions from indirect effects on broader macrophage physiology. Thus, mechanistic studies are needed to uncover how the absence of these genes increases bacterial burden or impacts TCS activation. Additionally, given the rigor of the statistical analysis, we expect many false negatives and encourage other investigators to query their genes of interest for all phenotypes tested in this study. Finally, due to the magnitude of this CRISPR screen, imaging was only performed at 7 hours post-infection. It is likely that additional antibacterial factors are important at different stages or exhibit different kinetics against intracellular bacteria that were not captured in this study.

These studies show that LytRS and WalRK are activated within *in vitro* macrophages and also *in vivo* in a murine infection model. However, additional work is still needed to uncover whether this *in vivo* activation is occurring specifically within the intracellular environment of macrophages. This study only focused on mutant macrophages with reduced TCS signaling. Additional experiments focusing on the reverse phenotype, mutant macrophages with increased bacterial TCS signaling, would also provide information into the biology of these systems within infection. Moreover, most of the experiments in this study use BMDMs, which represent only one macrophage lineage. Additional studies using tissue-resident macrophages, human macrophages, or other phagocytic cells are needed to expand the current understanding of *S. aureus*-immune cell interactions.

## METHODS

### Key resources table

| **REAGENT or RESOURCE** | **SOURCE** | **IDENTIFIER** |
|---|---|---|
| **Bacterial and virus strains** |  |  |
| See Table 1 for Bacterial Strains | This Paper | N/A |
| Mouse Sanger Arrayed Whole-Genome Lentiviral CRISPR Library | MilliporeSigma | Cat#MSANGERV |
| See Table S11 for custom lentiviral CRISPR Library for validation | MilliporeSigma | N/A |
| NegativeControl1 control lentivirus (LV04 U6-gRNA/hPGK-Puro-2A-tBFP) | MilliporeSigma | Cat#CRISPR18V |
| **Chemicals or reagents** |  |  |
| CellMask Deep Red | Invitrogen | Cat#C10046 |
| CellBrite Steady650 membrane staining kit | Biotium | Cat#30108 |
| ProLong Gold Antifade | Invitrogen | Cat#P36930 |
| Triton X-100 | Sigma Aldrich | Cat#T8787 |
| Paraformaldehyde, 16% | Electron Microscopy Sciences | Cat#50-980-488 |
| Heat-inactivated fetal bovine serum | R&D Systems | Cat#S11150 |
| TrypLE express | Thermo Fisher Scientific | Cat#12605010 |
| Pharm Lyse 1X (Lyse Lysing Buffer) | BD Pharm | Cat#555899 |
| Penicillin-Streptomycin Solution, 100x | Corning | Cat#MT30002CI |
| L-Glutamine | Corning | Cat#MT25005CI |
| NEBuilder HiFi DNA assembly | New England Biolabs | Cat#E2621S |
| Human serum | Sigma Aldrich | Cat#H4522 |
| Hygromycin B | Thermo Fisher Scientific | Cat#10687010 |
| Puromycin | Gibco | Cat#A1113803 |
| UltraPure Water | Invitrogen | Cat#10977-023 |
| Alexa Fluor Plus 405 Phalloidin [1:200] | ThermoFischer | Cat#A30104 |
| **Deposited data** |  |  |
| Raw microscopy images and segmentation masks (CRISPR screen) | This Paper | BioImage Archive<br>S-BIAD4474 |
| **Cell lines** |  |  |
| Mouse: iBMDMs Cas9 parent | Kiritsy, et al.<sup>95</sup> | N/A |
| Mouse: iBMDMs *Pxmp4*<sup>-/-</sup> | This Paper | N/A |
| Mouse: iBMDMs *Ncf2*<sup>-/-</sup> | This Paper | N/A |
| Mouse: iBMDMs *Aven*<sup>-/-</sup> | This Paper | N/A |
| L929 cells | ATCC | Cat#CCL-1; RRID:CVCL_0462 |
| **Organisms/strains** |  |  |
| Mouse: B6(Cg)-*Ncf2<sup>tm1b(EUCOMM)Wtsi</sup>*/DinJ | The Jackson Laboratory | RRID:IMSR_JAX:031778 |
| Mouse: *Pxmp4<sup>em1Jwkj</sup>* | Sperm to rederive mice provided by Johan W. Jonker Laboratory | MGI:7258107 |
| Mouse: *Kif21b<sup>tm2a(KOMP)Wtsi</sup>* | Provided by Matthias Kneussel Laboratory Muhia, M, et al.<sup>71</sup> | N/A |
| **Oligonucleotides** |  |  |
| See Table S10 for primers | This Paper | N/A |
| **Recombinant DNA** |  |  |
| See Table S9 for gBlocks ordered | This Paper | N/A |
| **Software and algorithms** |  |  |
| Geneious Prime | Geneious | RRID:SCR_010519; https://www.geneious.com/ |
| INCarta | Molecular Devices | N/A |
| Fiji | Open Source (ImageJ) | RRID:SCR_002285; Fiji (imagej.net) |
| NIS AR Elements Analysis | Nikon | RRID:SCR_014329 |
| Prism 10 | GraphPad | RRID:SCR_002798 |
| R v4.5.2 | R Core Team | RRID:SCR_001905; https://www.r-project.org |
| Original code (screen analysis pipeline) | This Paper | Zenodo: 10.5281/zenodo.24794767 |
| MDCStore | Molecular Devices | N/A |
| Green Button Go | Biosero | N/A |
| **Other** |  |  |
| ImageXpress Confocal HT.ai high-content imaging system | Molecular Devices | N/A |
| Bravo automated liquid-handling platform | Agilent | N/A |
| Poly-D-Lysine-coated 384-well black TC-treated microplates | Corning | Cat#356697 |
| 384-well V-bottom plates | Greiner | Cat#781280 |

#### Resource availability

##### Lead contact

Further information and requests for resources and reagents should be directed to and will be fulfilled by the lead contact, Eric P. Skaar.

##### Materials availability

All materials generated in this study are available from the lead contact upon request.

##### Data and code availability

All original code for the primary screen analysis has been deposited at Zenodo (10.5281/zenodo.24794767) and is publicly available as of the date of publication.

#### Ethics statement

All animal experiments were reviewed and approved by the Vanderbilt University Institutional Animal Care and Use Committee (Protocol number: M1900043-02). Procedures were performed in accordance with the institutional policies, the Animal Welfare Act, NIH guidelines, and the American Veterinary Medical Association guidelines on euthanasia.

#### Mouse husbandry

Experiments were performed using adult age-matched WT C57BL/6J, C57BL/6J *Ncf2*^-/-^, C57BL/6J *Kif21b*^-/-^, or C57BL/6J *Pxmp4*^-/-^ mice. Age-matched C57BL/6J mice were purchased from Jackson Laboratories. C57BL/6J *Ncf2*^-/-^ mice were obtained from Dr. Juhi Bagaitkar and were maintained through homozygous breeding^96^. C57BL/6J *Kif21b*^-/-^ mice were obtained from Dr. Matthias Kneussel, and the breeding colony was maintained through heterozygous breeding, allowing for the use of C57BL/6J WT littermate controls^71^. C57BL/6J *Pxmp4*^-/-^ mice sperm was obtained from Dr. Johan W. Jonker, and rederivation was performed using the Vanderbilt Genome Editing Resource (VGER)^70^. MiniMUGA analysis through Transnetyx was performed for all lines to ensure C57BL/6J genetic background. The breeding colony was maintained through heterozygous breeding, allowing for the use of C57BL/6J WT littermate controls, with the exception of the NCF2-deficient line, in which mice from Jackson Laboratories were used. For routine colony maintenance, mice were fed a standard chow diet (LabDiets; 5001 Laboratory Rodent Diet). For systemic infections, both sexes were infected at 8-11 weeks of age. For experimental endpoints, mice were humanely euthanized following IACUC protocol.

#### Cell culture conditions

Immortalized bone marrow-derived macrophages (iBMDMs) expressing Cas9 were a gift from Dr. Andrew Olive^95^ and cultured in DMEM (Fisher Scientific, 11995065) supplemented with 5% (vol/vol) heat-inactivated fetal bovine serum (HI-FBS) (R&D Systems, S11150) at 37°C in 5% CO_2_. Cells were trypsinized and passaged to a maximum of 15 passages using TrypLE express (Thermo Fisher Scientific, 12605010). To produce primary BMDMs, bone marrow was harvested from the femurs and tibiae of mice. Red blood cells were lysed using Pharm Lyse 1X (BD Pharm Lyse Lysing Buffer, 555899) according to the manufacturer’s recommendations. Afterward, cells were frozen in liquid nitrogen in DMEM supplemented with 20% HI-FBS and 10% DMSO. When needed, cells were thawed (day 1) and differentiated into macrophages by culturing in uncoated petri plates at 37°C in media comprising DMEM, 20% L929 cell supernatant, 20% FBS, 100 IU/mL penicillin, 100 µg/mL streptomycin (Corning, MT30002CI), and 2 mM L-glutamine (Corning, MT25005CI). On day 8, macrophages were collected using cold PBS and plated for the desired assays. All cell lines were tested for mycoplasma on a regular basis.

#### Bacterial strains

All strains used in this study are listed in Table 1. Strains were cultured in tryptic soy broth (TSB) (Fisher Scientific, DF0370-07-5) or on tryptic soy agar (TSA) (Fisher Scientific, DF0369-07-8) plates at 37°C with appropriate antibiotic selection when required. Liquid cultures were grown in 5 mL of TSB in 15 mL round-bottom polypropylene tubes with aeration lids at a 45° angle in an Innova44 incubator with shaking at 180 rpm. For all experiments, bacterial strains were streaked from glycerol stocks onto agar plates in order to isolate individual colonies. A single colony was then used to inoculate a liquid culture, which was grown for 16 h at 37°C with shaking. On the day of infection, a 1:100 back-dilution from the overnight culture was performed until bacterial cultures reached mid-exponential phase (2.5-3 h).

**Table 1:** Strains used in this study.

| Strain | Genotype | Plasmid | Description | Reference |
|---|---|---|---|---|
| *S. aureus* Newman | WT | None | Wild-type, methicillin-sensitive clinical isolate | <sup>98</sup> |
| *E. coli* DH5α | WT |  | *E. coli* strain used for cloning. Gift from Dr. Olaf Schneewind | Skaar Laboratory strain |
| *S. aureus* RN4220 | WT | pRN7023 | S. aureus strain RN4220/pRN7023 (SaPI1 integrase, *cat*194) | <sup>99</sup> |
| *S. aureus* Newman | *attC*::pJC1306 P*sarA*-sodRBS-mCherry*Sa* | pOS1 P<sub>neg</sub>GFP (promoterless control strain) | Newman strain constitutively expressing codon-optimized mCherry with the control reporter plasmid | This study |
| *S. aureus* Newman | *attC*::pJC1306 P*sarA*-sodRBS-mCherry*Sa* | pOS1 P<sub>*lrgA*</sub>GFP | Newman strain constitutively expressing codon-optimized mCherry with the LytRS-responsive reporter plasmid | This study |
| *S. aureus* Newman | *attC*::pJC1306 P*sarA*-sodRBS-mCherry*Sa* | pOS1 P<sub>*mprF*</sub>GFP | Newman strain constitutively expressing codon-optimized mCherry with the GraXRS-responsive reporter plasmid | This study |
| *S. aureus* Newman | *attC*::pJC1306 P*sarA*-sodRBS-mCherry*Sa* | pOS1 P<sub>*atl*</sub>GFP | Newman strain constitutively expressing codon-optimized mCherry with the WalRK-responsive reporter plasmid | This study |
| *S. aureus* Newman | *attC*::pJC1306 P*sarA*-sodRBS-mCherry*Sa* | pOS1 P<sub>*uhpT*</sub>GFP | Newman strain constitutively expressing codon-optimized mCherry with the HptRS-responsive reporter plasmid | This study |
| *S. aureus* Newman | *attC*::pJC1306 P*sarA*-sodRBS-mCherry*Sa* | pOS1 P<sub>*hrtA*</sub>GFP | Newman strain constitutively expressing codon-optimized mCherry with the HssRS-responsive reporter plasmid | This study |
| *S. aureus* Newman | *attC*::pJC1306 P*sarA*-sodRBS-mCherry*Sa* | pOS1 P<sub>*cysJ*</sub>GFP | Newman strain constitutively expressing codon-optimized mCherry with the AirRS-responsive reporter plasmid | This study |
| *S. aureus* Newman | *attC*::pJC1306 P*sarA*-sodRBS-mCherry*Sa* | pOS1 P<sub>*cap8A*</sub>GFP | Newman strain constitutively expressing codon-optimized mCherry with the KdpED-responsive reporter plasmid | This study |
| *S. aureus* Newman | *attC*::pJC1306 P*sarA*-sodRBS-mCherry*Sa* | pOS1 P<sub>*pstS*</sub>GFP | Newman strain constitutively expressing codon-optimized mCherry with the PhoPR-responsive reporter plasmid | This study |
| *S. aureus* Newman | *attC*::pJC1306 P*sarA*-sodRBS-mCherry*Sa* | pOS1 P<sub>*mgrA*</sub>GFP | Newman strain constitutively expressing codon-optimized mCherry with the ArlRS-responsive reporter plasmid | This study |
| *S. aureus* Newman | *attC*::pJC1306 P*sarA*-sodRBS-mCherry*Sa* | pOS1 P<sub>*qox*</sub>GFP | Newman strain constitutively expressing codon-optimized mCherry with the SrrAB-responsive reporter plasmid | This study |
| *S. aureus* Newman | *attC*::pJC1306 P*sarA*-sodRBS-mCherry*Sa* | pOS1 P<sub>*NWMN1231*</sub>GFP | Newman strain constitutively expressing codon-optimized mCherry with the Tcs7RS-responsive reporter plasmid | This study |
| *S. aureus* Newman | *attC*::pJC1306 P*sarA*-sodRBS-mCherry*Sa* | pOS1 P<sub>*psmβ1*</sub>GFP | Newman strain constitutively expressing codon-optimized mCherry with the AgrAC-responsive reporter plasmid | This study |
| *S. aureus* Newman | *attC*::pJC1306 P*sarA*-sodRBS-mCherry*Sa* | pOS1 P<sub>*narG*</sub>GFP | Newman strain constitutively expressing codon-optimized mCherry with the NreCAB-responsive reporter plasmid | This study |
| *S. aureus* Newman | *attC*::pJC1306 P*sarA*-sodRBS-mCherry*Sa* | pOS1 P<sub>*ctsR*</sub>GFP | Newman strain constitutively expressing codon-optimized mCherry with the BraRS-responsive reporter plasmid | This study |
| *S. aureus* USA300 LAC | *attC*::pJC1306 P*sarA*-sodRBS-mCherry*Sa* | pOS1 P<sub>*efb*</sub>GFP | Background strain used to make this strain is cured of antibiotic resistant plasmids and have erythromycin and tetracycline sensitivity<br>Newman strain constitutively expressing codon-optimized mCherry with the SaeRS-responsive reporter plasmid | This study |
| *S. aureus* Newman *lytS*::Tn | *attC*::pJC1306 P*sarA*-sodRBS-mCherry*Sa* | pOS1 P<sub>*lrgA*</sub>GFP | Newman strain constitutively expressing codon-optimized mCherry with a transposon insertion in *lytS* and with the LytRS-responsive reporter plasmid | This study |

To generate fluorescent *S. aureus*, the pJC1306 vector was utilized for chromosomal integration of mCherry at the SaPI1 attachment site, as previously described^97^. Briefly, mCherry codon-optimized for *S. aureus* downstream of the *sarA* promoter and the *sod* ribosome binding site was amplified from a plasmid gifted by Dr. Victor Torres using primers VRR_0001 and VRR_0002. The PCR fragment was then cloned into the multiple cloning site of pJC1306 after restriction digestion with EcoRI and BamHI and using NEBuilder HiFi DNA assembly (New England Biolabs, E2621S). The resulting plasmid pJC1306 P_sarA::sodRBS_mCherry_Sa_ was then transformed into DH5α and subsequently into RN4220/pRN7023 (RN9011), and chromosomal integration was confirmed as previously described^97^. The plasmid was then transduced into the *S. aureus* Newman or USA300 WT background by phage transduction via φ85.

To generate the TCS reporter strains, gBlocks containing an overlapping region with the pOS1 plasmid, an EcoRI restriction site, the promoter of interest, codon-optimized GFP, a BamHI restriction site, and an overlapping region with pOS1 were designed. The sequences for all these constructs are shown in Table S9. The promoters of interest as identified in the *S. aureus* MW2 strain genome from Rapun-Araiz, B. *et al.*^21^ were mapped to the Newman genome. For a few sequences, the complexity didn’t allow gBlocks to be ordered, so they were PCR amplified instead. For P*_1231_*, primers VRR_0047 and VRR_0048 were used to clone the promoter region from gDNA; primers VRR_0049 and VRR_0050 were used to clone the GFP sequence from the pOS1 P*_lrgA_*GFP generated in this study. For P*_cap8A_*GFP, primers VRR_0051 and VRR_0052 were used to clone the promoter region from gDNA; primers VRR_0053 and VRR_0050 were used to clone the GFP sequence from the pOS1 P*_lrgA_*GFP generated in this study. For Pneg, primers VRR_0122 and VRR_0123 were used to amplify GFP without any promoters. gBlocks were then cloned into digested pOS1 (EcoRI and BamHI) using NEBuilder HiFi DNA assembly mix and transformed into DH5α. pOS1 plasmids containing the reporter sequences were purified from DH5a, and transformed into RN4220. Subsequently, plasmids were purified from RN4220 and transformed into *S. aureus* Newman *attC*::pJC1306 P*_sarA_*-sodRBS-mCherry*Sa*. The exception was for pOS1 P*_efb_*GFP, responsive to SaeRS, that was cloned into USA300 LAC *attC*::pJC1306 P*_sarA_*-sodRBS-mCherry*Sa* as the Newman background has a mutation in this TCS system. All plasmids were also sequenced and confirmed with whole-plasmid sequencing using Plasmidsaurus.

To generate the *lytS*::Tn strain with the LytRS-responsive plasmid (pOS1 P*_lrgA_*GFP), a *lytS*::Tn mutant in the fluorescent background was first generated. Phage transduction of *lytS::erm* from Nebraska Transposon Mutant Library (NTML) strain NE147 into Newman *attC*::pJC1306 P*_sarA_*-sodRBS-mCherry*Sa* via φ85. Then, the pOS1 P*_lrgA_*GFP plasmid was transformed into *lytS*::Tn *attC*::pJC1306 P*_sarA_*-sodRBS-mCherry*Sa*. This strain was confirmed by whole-genome sequencing at SeqCoast Genomics.

In experiments requiring opsonization of bacteria, 2.5-3 h subcultures were washed with phenol red-free DMEM (Gibco, 21063029) and resuspended in a solution containing 50% DMEM, 50% human serum (Sigma Aldrich, H4522), and chloramphenicol (10 μg/mL).

#### Bacterial growth assays

Overnight cultures were grown from three independent colonies in TSB with 10 ug/mL of chloramphenicol. The microplate setup for each condition is described below. Measurements were performed in 96-well flat-bottom, black-wall plates (Greiner, 655090). After setup, cultures were grown at 37°C with shaking, and TCS activation was monitored every hour by fluorescence (excitation 479/20 nm, emission 520/20 nm), and growth was monitored by optical density at 600 nm using a BioTek Cytation 5 plate reader.

For treatment with (1) VU0120205 (VU205) to activate the LytRS-responsive strain or (2) hemin to activate the HssRS-responsive strain, overnight cultures were washed with PBS, subcultured 1:100 into 5 mL of RPMI with 1% casamino acids in round-bottom polypropylene tubes, and grown shaking for 2.5 h. From these cultures, 198 µL was added to 96-well plates and spiked with (1) 2.5 µM VU205 (Vanderbilt University Molecular Synthesis Core) in DMSO, or (2) 8 µM hemin (Frontier Specialty Chemicals H651-9) diluted in 100 mM NaOH. Plates were grown as described above. For treatment with low phosphate to activate the PhoPR-responsive strain, overnight cultures were washed twice with phosphate-free M9-based medium (PFM9^100^), diluted 1:10 in fresh PFM9, and then diluted again 1:100 in PFM9 with appropriate phosphate levels to 96-well plates, for a total volume of 200 µL. For low phosphate, potassium phosphate buffer was added to a final concentration of 250 μM, and for high phosphate, 2 mM was used. Plates were grown as described above. To treat with low glucose to activate the AgrAC-responsive strain, overnight cultures were washed with PBS and subcultured 1:50 into RPMI (Gibco, 11835030) containing 1% casamino acids in 96-well plates. Plates were grown as described above.

#### Confocal microscopy with Airyscan of infected macrophages

Immortalized bone marrow-derived macrophages were seeded at 5 × 10^4^ in 100 µL of media into µ-Slide 18 Well Glass Bottom well plates (Ibidi, 81817). The next day, 1:100 *S. aureus* subcultures of each reporter strain from overnight cultures were grown at 37°C with shaking for 2.5 h. After incubation, the bacteria were opsonized for 30 min as described above. During opsonization, macrophages were stained with CellMask Deep Red by incubating the samples in phenol red-free DMEM + 5% FBS + 1:4000 CellMask Deep Red (Invitrogen, C10046) for 20 min. Cells were then washed twice with phenol red-free DMEM. Once opsonization was complete, bacterial cultures were prepared for infection of macrophages at an MOI of 10 in 100 μL of phenol red-free DMEM + 5% FBS.

Infected macrophages were then imaged live using a Zeiss LSM 880 with a Plan Apochromat 63x/1.4 Oil lens. To image all the strains live with limited photobleaching, the step size for the highest 3D resolution was not used. Instead, these images were processed using Airyscan 2D processing. Imaging started at 1 hpi, and images were acquired at 1-hour intervals. The microscope was enclosed in a temperature-controlled chamber at 37°C with CO_2_ at 5%. Files were opened with Zen 3.8, and all analyses were applied consistently across all imaging sessions using 2D Airyscan processing with a processing strength of 7. After Airyscan processing, files were converted to Imaris format, maximum-intensity projections were generated, and each image was normalized to the same maximum intensity and minimum intensity across all channels.

#### Tape Strip skin infection model

Female 6-8-week-old C57BL/6J mice were utilized for this infection model. Mice were weighed, then anesthetized with an intraperitoneal injection of Avertin (Sigma, T48402-5G). To disrupt the skin barrier, a 1 cm^2^ piece of Tensoplast® tape was firmly applied to the outer ear and then briskly removed. This process was repeated until the skin appeared irritated and glistened (this required 10-12 strips of tape). Following tape stripping, 5 × 10^7^ CFU in 5 µL was placed on the stripped area and spread with a 10 µL pipette tip. The mice were then left on their sides for 5 minutes to allow the inoculum to dry thoroughly before being returned to their cages to recover. Mice were humanely euthanized by CO_2_ inhalation 24 hpi. The ears were then removed and placed in 4% paraformaldehyde for 18 hours at 4 °C. Following 18 hours of fixation, tissue samples were moved to 1X PBS and stored at 4 °C until needed for two-photon excitation imaging.

#### Two-photon excitation imaging

Fixed ears were individually mounted in UltraPure™ Low Melting Point Agarose. Once ready for imaging, a thin layer of water was added atop the solidified agarose, and the dish was placed on the Nikon AX R MP multi-photon microscope (Nikon Corporation, Tokyo, Japan) stage. Z-stacks were acquired using an Apo LWD 25x/1.1W dipping lens at a zoom of 4. The voxel size was 0.17 µm × 0.17 µm x 0.3 µm. The 920 nm tunable laser output of a dual-output Insight X3 laser was used for second harmonic generation (SHG) from collagen and to excite GFP. The fixed laser output at 1045 nm was used to excite mCherry. The emission signals were collected on the DAPI, GFP, and Cy3.5 channels, respectively.

The z-stacks were visualized and analyzed using Imaris (Oxford Instruments, UK). The following intensity display settings were used for visualization in Imaris: DAPI: min. = 250, max. = 1150, GFP: min. = 1000, max. = 3000, Cy3.5 min. = 350, max. = 845, Gamma was always set at 1.0. The bandwidth of the DAPI channel is 400-492 nm. The SHG emission spectrum has a peak at 460 nm when excited with a 920 nm laser. In some z-stacks, the SHG signal was confined to deeper layers in the tissue (z-stack), where it is well separated from the bleed-through signal in the DAPI channel. In those cases, for visualization only, we created an extra channel in Imaris in which the SHG channel is free of bleed-through signal by using a contour-surface-based mask to crop the SHG data from the crossover signal.

#### CRISPR Screen mutagenesis, infection, and imaging

The mouse Sanger Arrayed Whole-Genome Lentiviral CRISPR Library (MSANGERV) from MilliporeSigma was obtained in virus format (lentiviral particles) and contains at least 1 × 10^6^ viral particles/mL per clone, as determined by p24 assay, and arrayed across 118 384-well plates. There are two gRNA clones per protein-coding gene, one clone per well, totaling over 40,000 confirmed sequence clones to 20,386 mouse genes. The vector in these lentiviral particles is U6-gRNA/PGK-Puro-2A-BFP. The library map is available in Supplemental Table 8.

For every CRISPR screen run, 6-8 library plates were run at a time. Immortalized bone marrow-derived macrophages containing Cas9 (iBMDMs Cas9) were thawed from liquid nitrogen and passaged twice in the presence of 50 µg/mL hygromycin B (Thermo Fisher Scientific, 10687010) to select for Cas9-expressing cells. All liquid handling was performed using a Bravo (Agilent) automated liquid-handling platform for high-precision pipetting. The Bravo is enclosed in a Class II biosafety cabinet (HEPA-filtered environment). On day 1, cells were seeded at 2.5 × 10^3^ in 30 µL of DMEM + 5% FBS into a Poly-D-Lysine-coated 384-well black TC-treated microplates (Corning, 356697). The following day (day 2), lentiviral CRISPR library plates were used to transduce adherent iBMDM Cas9 cells as described below. Control lentivirus (NegativeControl1 in LV04 U6-gRNA/hPGK-Puro-2A-tBFP Sanger lentivirus format, sequence ‘CGCGATAGCGCGAATATATT’) was aliquoted in wells O17-O24 in each library plate at a titer of 3.4 × 10^6^ particles/mL. A v-bottom-shaped 384-well plate (Greiner, 781280) was prepared with 20 µL of media (phenol red-free DMEM + 5% FBS) containing 8 µg/mL polybrene, and 3.4 µL of virus from the library plate was added. Then, 20 µL of this solution was added to the iBMDM cells. Spin transduction was performed at 960 x g for 90 min at 37°C. After spinning, the lentivirus-containing media was removed, and 50 µL of fresh media (phenol red-free DMEM + 5% FBS) was added. Cells were incubated at 37°C with 5% CO_2_. On day 3, cells were left in the incubator without media change but were checked for health and viability.

On day 4, the cell culture medium was replaced with 50 µL of medium containing 5 µg/mL puromycin (Gibco, A1113803) to select for transduced cells. Fresh media with puromycin was also added on days 5 and 6. On day 7, the media was removed, and cells were washed with 30 µL of 1X PBS. Afterward, the PBS was removed, and 15 µL of TrypLE was added to each well. Cells were incubated at 37°C for 30 min. Fresh media (30 µL) was added to each well to neutralize the reaction. Using the Bravo liquid handler, media was pipetted up and down in the center and at each corner of the well to lift the macrophages. Two copy plates of the gene-edited macrophages were prepared by adding 10 μL of cells to 30 μL of fresh media in two new 384-well Poly-D-lysine-coated plates. Cells were incubated again at 37°C, 5% CO_2_ for 2 days.

On day 9, CRISPR-edited macrophages were infected with *S. aureus* as described below. Overnight *S. aureus* cultures (WT P*_lrgA_*GFP, WT P*_atl_*GFP, *lytS*::Tn P*_lrgA_*GFP) were subcultured 1:100 into TSB containing 10 µg/mL chloramphenicol and incubated at 37°C with shaking for 2.5 h. After incubation, cultures were washed with phenol red-free DMEM (Gibco, 21063029) and resuspended in a solution containing 50% phenol red-free DMEM, 50% human serum (Sigma Aldrich, H4522), and 10 µg/mL chloramphenicol. The cultures were then incubated at 37°C with shaking for 30 min to opsonize the bacteria. After opsonization, the OD_600_ of bacterial cultures was measured, and the appropriate number of bacteria was added to a master mix of phenol red-free DMEM + 5% FBS + 1:4000 CellMask Deep Red (Invitrogen, C10046) to infect macrophages at an MOI of 10 in 30 µL per well. This solution was then added to each of the 384-well plates with selected, gene-edited macrophages. Plates were centrifuged for 2 min at 280 × g and incubated at 37°C for 30 min to allow phagocytosis. After 30 min, the plates were washed three times with 30 µL of PBS. Fresh phenol-red-free DMEM with 5% FBS (30 µL) was added to the plates, and infection was allowed to proceed for 7 h at 37°C with 5% CO_2_. Infected macrophages were fixed with 4% paraformaldehyde and plates were sealed for microscopy.

To image the screen plates, a Molecular Devices ImageXpress confocal (HT.ai) high-content imaging system was utilized in the Vanderbilt High-throughput Screening core facility. Plates were sealed and set up on a robotic integrated system containing the ImageXpress Confocal HT.ai, a Precision robot plate handler, plate hotels, and Biosero Green Button Go scheduling software for automated imaging. ImageXpress Confocal HT.ai was equipped with a confocal module and a dual spinning disk with a 50 µm slit for high-throughput confocal imaging. Additionally, it had an 8-line solid-state laser light source with blue-to-near-infrared (386/23 to 740/13 nm) filters, Nikon 40X air S Plan Fluor ELWD lens, and a scientific 4.2MP CMOS camera. An auto-correction for fluorescence was applied to imaging. Exposure times were 100 ms for CellMask Deep Red, 1000 ms for GFP, and 500 ms for mCherry for every plate in the screen. Data were collected and stored using an MDCStore enterprise-level database.

#### CRISPR Screen – Cell and bacterial segmentation

Raw images were exported in INCarta format for processing in the INCarta software (Molecular Devices) and run through a custom analysis module. In this module, segmentation models were trained for macrophage signal (CellMask), TCS-positive signal (GFP), and bacteria-positive signal (mCherry). For the macrophages, the segmentation tool used was SINAP, trained by repeatedly drawing individual macrophages. Objects touching the edges of the ROI were excluded. To the macrophages, a collar radius of 3 µm was added to allow analysis of bacteria that escaped a lysed macrophage or were loosely associated with it. For bacterial signals (GFP and mCherry), the “robust puncta” segmentation tool was used. In both cases, the minimum diameter was 0.5 µm, the maximum was 100 µm, and noise removal was applied. For GFP, a sensitivity score of 80 was used, and for mCherry, a sensitivity score of 26 was used. The bacterial signal was assigned as “child,” with macrophages as “parent,” to obtain the bacterial signal per macrophage.

#### CRISPR Screen data analysis

To identify genes significantly affecting bacterial burden and TCS reporter activity in the CRISPR screen, a multi-metric analytical pipeline was implemented. The parameters used in this study can be found in Supplementary Table 7. This approach integrated both *z*-score and Log_2_ fold-change (Log_2_FC) analyses across multiple imaging metrics: *z*-score identified wells with outlier population-level measurements, while Log_2_FC quantified directional deviation relative to controls.

Z-score metrics were calculated by subtracting the plate mean from each well value and dividing by the plate standard deviation (SD). For each metric, CRISPR mutants were classified as hits if the *z*-score exceeded 2 (i.e., more than two SD from the plate mean) for the phenotype of bacterial burden, and a z-score of <1.5 was utilized for the TCS-reporter phenotype.

Log_2_FC analysis compared each well of a CRISPR mutant to each of 3 wells of the Scrambled gRNA control and calculated the log_2_ fold change. To complement the Log_2_FC analysis with a distribution-level significance test, we compared per-cell fluorescence measurements in each experimental well with those in the control wells (Scrambled gRNA) on the same plate using a two-sample unpaired Wilcoxon rank-sum test. For each plate, this produced one *p*-value per experimental well–control well pair. Because multiple control wells were present per plate, the resulting *p*-values across all control comparisons for a given experimental well were synthesized into a single summary *p*-value by taking their median. To control for multiple comparisons across all experimental wells screened per bacterial strain, the summary *p*-values were adjusted using the Benjamini-Hochberg procedure, applied independently for each strain. The resulting adjusted *p*-values are referred to throughout as the false discovery rate (FDR). Genes were considered significant if they exhibited Log_2_FC > 1 and -Log_10_(adjusted *p*-value) > 1.3 (corresponding to adjusted p < 0.05).

To generate final hit lists, results from all *z*-score metrics and the Log_2_FC/FDR analysis were aggregated per gene. Genes were retained as candidates if they met significance thresholds (see Tables S4-S6) across both gRNAs targeting the same gene (double hits), minimizing false positives by requiring concordant effects from independent perturbations. Candidate genes were then ranked by the number of metrics in which they qualified as hits, and the resulting list was manually reviewed for biological plausibility and prioritized for experimental validation. Consolidation of the original analysis scripts into the deposited code repository was assisted by Claude (Anthropic), and the consolidated pipeline was verified against the original analysis outputs.

#### Cell line mutagenesis

Targeted disruption of genes was performed using the guide RNAs as follows: *Ncf2*: CTGCGTCAAGGCCTCTTTAAGG, *Pxmp4*: ATCCGGGCCCCTCATGCACTGG, *Kif21b*: ATCTGTACCTCCGTTACCCCGG, *Aven*: TCACAGTTCCGATTTGCTGAGG. Lentiviral particles from the lentiviral library were used to transduce iBMDMs expressing Cas9. Clonal selection of mutant cells was performed by dilution plating. Expanded clone populations were screened with primers below, followed by Sanger sequencing of TOPO-cloned PCR products (Invitrogen, 450641). Resulting mutations are highlighted in Figure S3. Primers: *Ncf2*: VRR_0126, VRR_0127, *Pxmp4*: VRR_0154, VRR_0155, *Kif21b*: VRR_0164, VRR_0165, *Aven*: VRR_0156, VRR_0157

#### Kinetic high-content imaging

Primary BMDMs or iBMDMs were infected as previously described for the CRISPR screen. Primary BMDMs were infected at an MOI of 5 and imaged for 9 h, whereas iBMDMs were infected at an MOI of 10 and imaged for 7 h, as these conditions were optimized for each cell type. Normalized and opsonized *S. aureus* cultures were used to determine the appropriate bacterial concentration, which was then added to a master mix of DMEM + 5% FBS + 1:4000 CellMask Deep Red (Invitrogen, C10046) to infect macrophages in 30 µl per well. Plates were centrifuged for 2 min at 280 × g and incubated at 37°C for 30 min to faciliate phagocytosis. After 30 min, the plates were washed three times with 30 µL of PBS. Fresh phenol red-free DMEM containing 5% FBS (30 µL) was added to the plates. To image infection in live macrophages, the Molecular Devices ImageXpress confocal (HT.ai) system was used. The plate containing infected macrophages was sealed with a breathable seal and loaded into the high-content imaging system (ImageXpress Confocal HT.ai) with the temperature set to 37°C and CO_2_ at 5%. Imaging was performed as described above for the CRISPR screen, with time-series imaging every 1 h.

#### Mouse systemic infection

Single colonies of *S. aureus* were grown on TSA plates at 37°C. The day before infection, single colonies were inoculated into TSB and incubated overnight at 37°C. On the day of infection, bacteria were subcultured into TSB for 3 h. Bacteria were then washed three times and resuspended in PBS. Mice were anesthetized and infected retro-orbitally with 2-3 x 10^7^ bacteria in 100 µl of PBS. Infection proceeded for 20 h in *Ncf2*^-/-^ mice or 96 h in all other genotypes, after which mice were humanely euthanized and organs harvested to determine bacterial burdens. The number of bacteria was determined by homogenizing spleens and lungs in sterile PBS with a bullet blender tissue homogenizer and Navy bullet blender tubes (Next Advance, NAVYE5). CFUs were enumerated using serial dilutions plated on TSA.

#### Immunofluorescence staining of cells

Cells plated on acid-washed glass coverslips (12 mm diameter, #1.5) were infected, fixed with 4% PFA for 20 min at room temperature (RT), and permeabilized with 0.1% Triton X-100 in PBS for 10 min at RT. Cells were blocked with 5% BSA in PBS for 1 h at RT. Samples were incubated with Alexa Fluor 405-phalloidin (1:200) (Invitrogen) for 1 h at RT, rinsed, and mounted using ProLongTM Gold Antifade Mountant reagent (Invitrogen, P36930).

A Nikon A1plus inverted microscope equipped with 405-, 488-, 568-, and 647-nm excitation lasers was used for confocal microscopy. Samples were imaged with a Plan Fluor 40x oil DIC HN2 lens (1.3 numerical aperture). Segmentation analysis of these images was performed in Nikon Elements software. Raw images were segmented using threshold values. Length, width, and elongation parameters were determined. High-resolution volumes were collected using a Nikon AX/AXR confocal microscope with N-SPARC, equipped with the Plan Apo lD 100x oil OFN25 DIC N2, 1.45 numerical aperture lens. All samples were imaged at 1024 x 1024 resolution, and z-stacks were taken from the bottom to the top with a step size of 0.1 μm.

#### Live imaging videos in Kif21b-deficient macrophages

For live imaging, macrophages (5.5 × 10^4^) were plated on a µ-Slide 8 Well high Glass Bottom (Ibidi, 80807-90) in 300 µL of complete media. After 1 day, cells were rinsed with PBS and incubated with CellBriteSteady650 membrane dye (Biotium, 30108) in FluoroBrite^TM^ DMEM (Gibco, A1896701) for 30 min at 37°C. High-resolution live imaging was performed using a Nikon N-SPARC Ti2 microscope, Plan APO 20x OFN25 DIC N2, 0.8 numerical aperture lens. Images were collected at 1024 × 1024 resolution every 5 min for 7.5 h. Kinetic microscopy images were segmented using CellposeSAM (version 4.2.1) with default options using a custom Python script. The resulting segmentations were tracked using the Trackmate (version 7.14.0) plugin for Fiji (version 1.54p) and a custom automation script. Segmentations were tracked using the Label Image Detector and the Advanced Kalman Tracker with no segment splitting or merging. Tracks with a duration of fewer than 30.43 frames were removed from the analysis. Track statistics were evaluated by Trackmate and were defined as follows: displacement represents the distance between a cell’s starting and ending locations, mean speed was calculated by dividing the distance traveled by a cell (μm) by the duration of each track (seconds), and the confinement ratio represented the displacement divided by the total distance traveled by the cell.

#### Computational tools and statistical analysis

Sequence analysis and alignments were performed using Geneious Prime. Tools and statistical analysis for the CRISPR screen are described above. Data were otherwise imported into GraphPad for graphics generation and statistical analysis, as indicated in the figure legends. Data are presented as mean ± SEM unless otherwise noted in the figure legend. Significance was set as *p* < 0.05 and denoted as: * *p* < 0.05, ** *p* < 0.01, *** *p* < 0.001, and **** *p* < 0.0001. Sample sizes are indicated in the figure legends.

## ACKNOWLEDGEMENTS

This research was supported by the NIH grants (R01AI150701). E.P.S. was supported by the Ernest W. Goodpasture Chair in Pathology. V.M.R.R. was supported by the Howard Hughes Medical Institute as an HHMI Hanna Gray Fellow and by the Academic Pathways program from Vanderbilt University. V.M.R.R. also received support from the Postdoctoral Enrichment Program Award from the Burroughs Wellcome Fund. The Vanderbilt HTS Core receives support from the Vanderbilt Institute of Chemical Biology and the Vanderbilt Ingram Cancer Center (P30 CA68485). The Confocal ImageXpress HT.ai automation system was supported by an S10 shared equipment grant (S10OD028719). J.A.B. is supported by an NCI Research Specialist Award (R50CA211206). Confocal imaging (Zeiss LSM 880 Airyscan (NIH S10, 1S10OD021630-01)) and two-photon imaging (Nikon AX R MP (NIH S10, 1S10OD032216-01A1)) were performed at the Vanderbilt Cell Imaging Shared Resource (CISR) (supported by NIH grants CA68485, DK58404, and EY08126). Other support included T32AI112541 (C.S.L.). Deutsche Forschungsgemeinschaft grant 523862973 (KN556/18-1) supported MK.

## AUTHOR CONTRIBUTIONS

Conceptualization: VMRR, JPB, JAB, TPH, EPS

Investigation: VMRR, JPB, CBV, JAF, JAB, TPH, MH, OB, SDM, BEA, LS, TV, RT, CSL, MT, EPS

Formal Analysis: VMRR, JPB, CBV, MH, OB, RT

Resources: AO, MK, JWJ

Supervision: VMRR, JPB, EPS

Writing – original draft: VMRR, EPS

Writing – review and editing: VMRR, JPB, CBV, JAF, JAB, TPH, MH, OB, SDM, BEA, LS, TV, RTP, CSL, SM, MK, JWJ, AO, RMB, JGM, MT, EPS (All authors)

## DECLARATION OF GENERATIVE AI AND AI-ASSISTED TECHNOLOGIES IN THE MANUSCRIPT PREPARATION PROCESS

During the preparation of this work, the authors used Claude (Anthropic) to assist with organizing and documenting the analysis code for public release and with preparing the image data deposition. After using this tool, the authors reviewed and edited the content as needed and take full responsibility for the content of the published article.

---

**Supplemental Figure 1:**
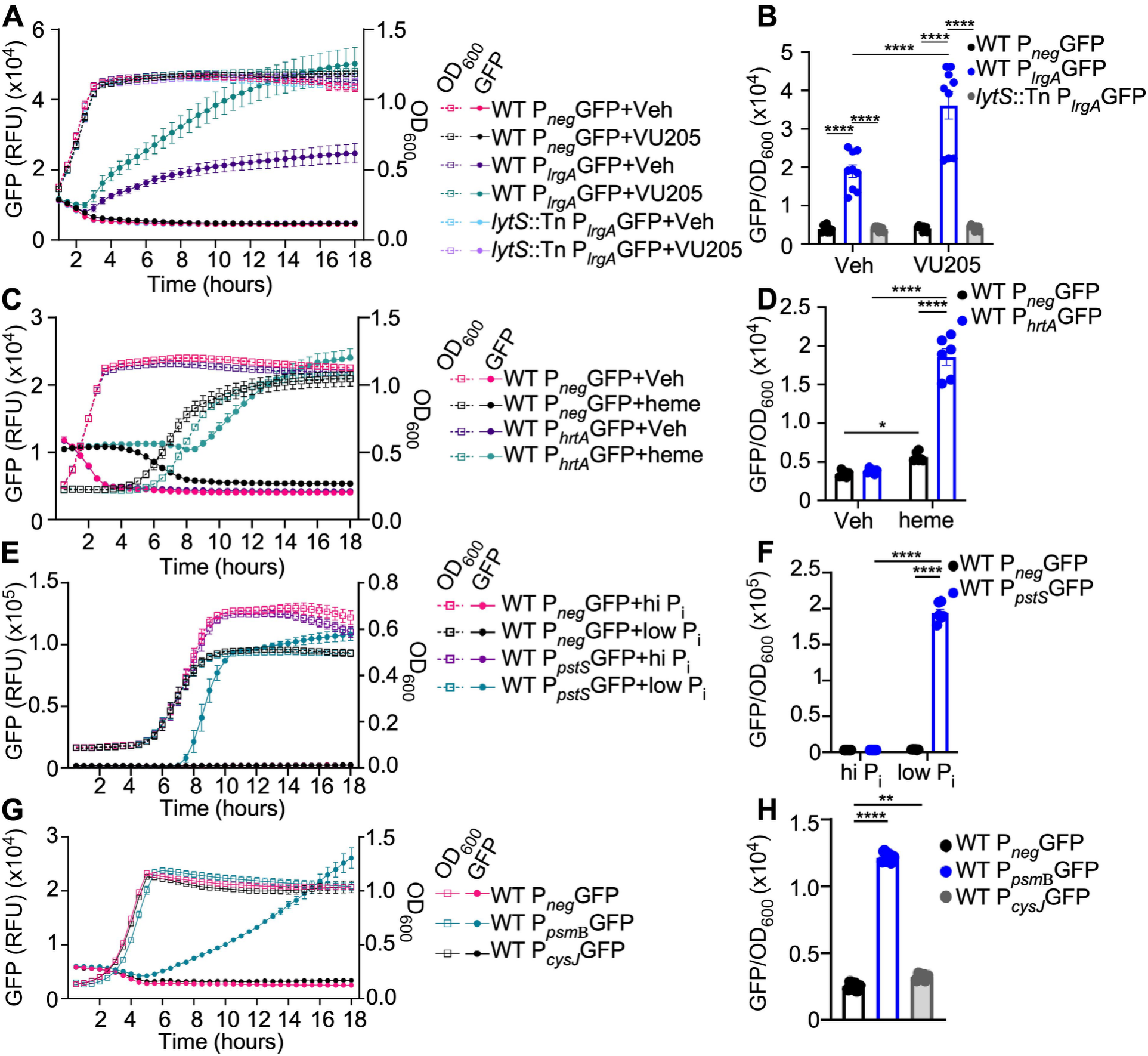
Validation of TCS-responsive reporter strains. Growth (OD_600_) and GFP fluorescence kinetics were measured for cultures of *S. aureus* (A-B) *S. aureus* WT P_neg_GFP, WT P*_lrgA_*GFP, or *lytS*::Tn P*_lrgA_*GFP in vehicle or 2.5 μM VU205 were monitored for 18 h. Data shown are averages of three independent experiments (mean ± SEM). (C-D) *S. aureus* WT P_neg_GFP or WT P*_hrtA_*GFP in vehicle or 8 μM hemin were monitored for 18 h. Data shown are averages of two independent experiments (mean ± SEM). (E-F) *S. aureus* WT P_neg_GFP or WT P*_pstS_*GFP in low phosphate (250 μM) or high phosphate (2 mM) were monitored for 18 h. Data shown are averages of two independent experiments (mean ± SEM). (G-H) *S. aureus* WT P_neg_ GFP, WT P*_psmB1_* GFP, or WT P*_cysJ_* GFP in low glucose were monitored for 18 h. Data shown are averages of two independent experiments (mean ± SEM). (B, D, F, H) Relative signaling (GFP) normalized to growth (OD_600_) at 12 h. Statistical analysis was performed with two-way ANOVA and Tukey’s multiple comparison test: *P < 0.05, **P < 0.01, ***P < 0.001, ****P < 0.0001, ns = not significant.

**Supplemental Figure 2:**
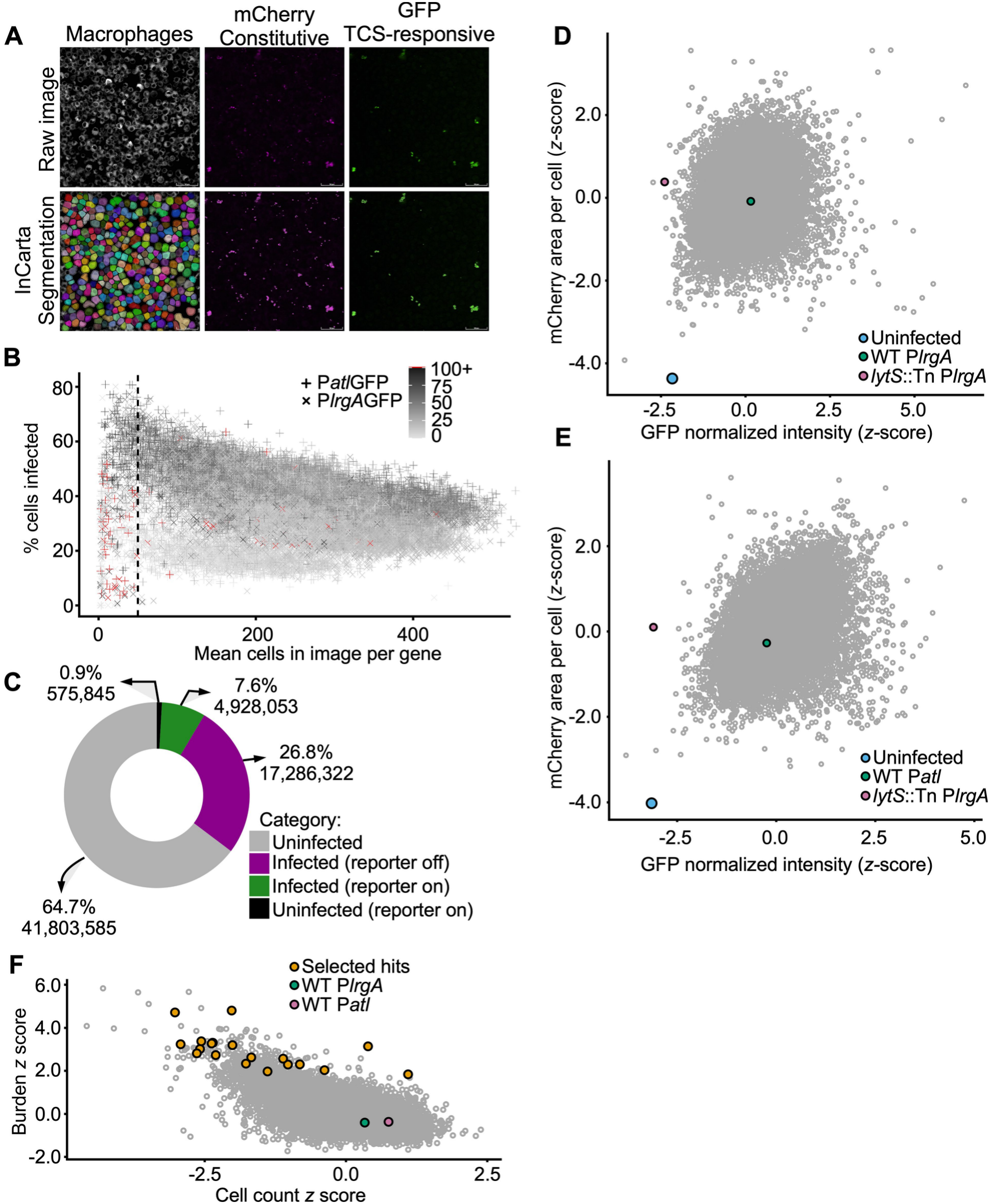
Quality control of the high-content imaging analysis pipeline for the genome-wide CRISPR screen. (A) Representative INCarta segmentation of macrophage and bacterial signal. (B) Full data from the CRISPR screen showing the average number of cells per image and percent of cells infected. The + and x symbols indicate the strain used for infection, either with the P*_lrgA_*GFP or P*_atl_*GFP reporter strains. The percentage is represented in grayscale and in red are percentage values above 100. (C) Percentage of cell populations after data acquisition and segmentation. (D-E) Full dataset from CRISPR screen showing the calculated z-score for mCherry area per cell and GFP normalized intensity. (D) contains the WT P*_lrgA_* reporter data, and (E) contains the WT P*_atl_* reporter data. (F) Calculated z-score for cell count and bacterial burden.

**Supplemental Figure 3:**
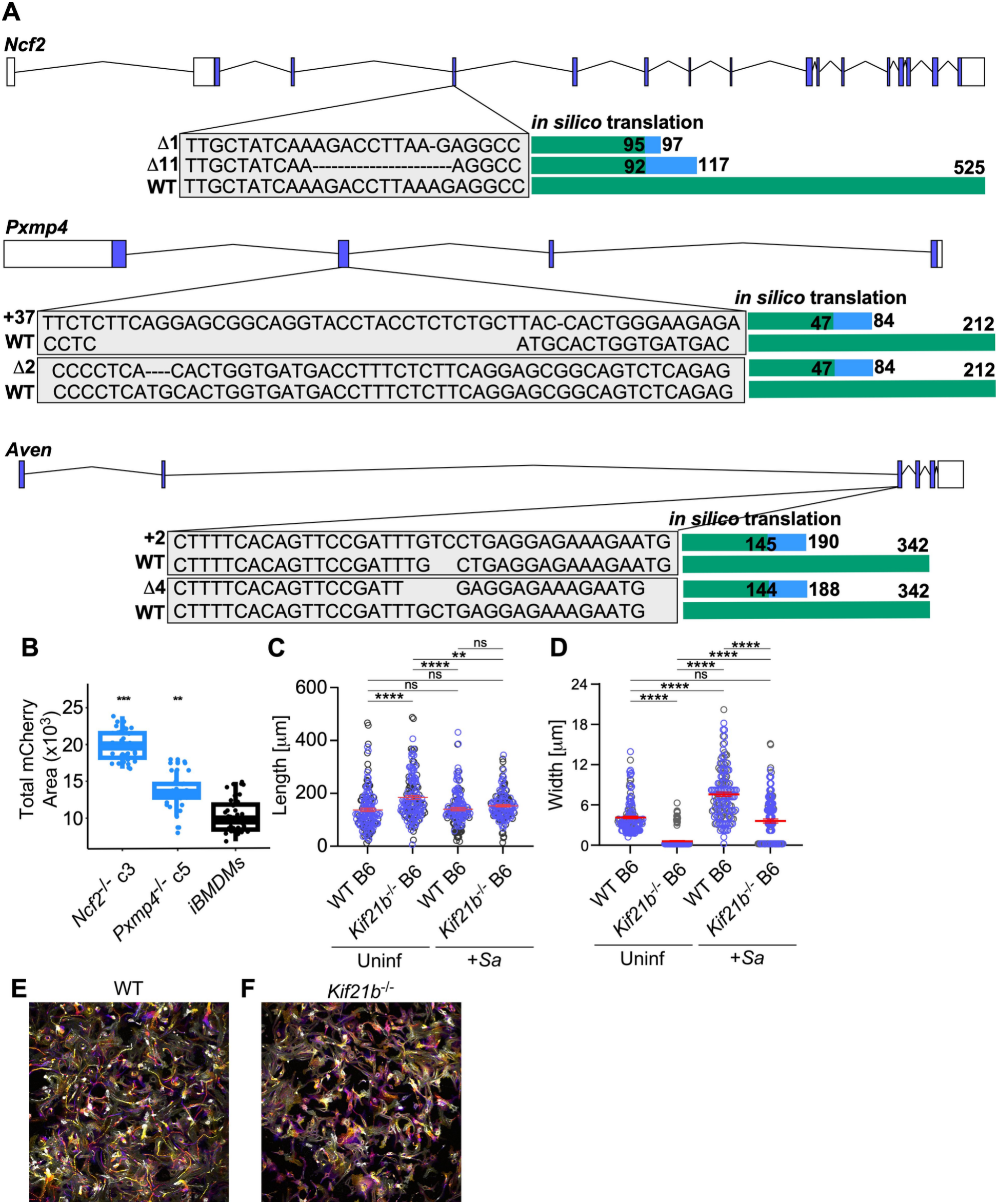
Antibacterial factors in macrophages for control of *S. aureus.* (A) Generation of *Ncf2-, Pxmp4*-, and *Aven*-deficient cell lines showing the sequence of both alleles. In teal is the *in silico* translation. The part represented in blue is the protein sequence after the frameshift that would not match the native sequence. (B) Total mCherry area at 7 hpi in *Ncf2*- or *Pxmp4*-deficient iBMDMs infected with *S. aureus* at an MOI of 5. Statistical analysis was performed using total mCherry area per well at 7 hpi was compared between each knockout cell line and the parental control iBMDM line by two-sided Wilcoxon rank-sum test, with Benjamini–Hochberg correction across cell lines. ROI-level values were summed to one value per well before testing; the well is the unit of analysis. **P < 0.01 and ***P < 0.001 indicate differences between each genotype and WT iBMDMs. Individual circles represent data from three independent ROIs per well across 3 independent experiments. (C-D) WT or *Kif21b*^-/-^ BMDMs were infected with *S. aureus* at an MOI of 5. At 7hpi, cells were fixed and stained for F-actin (cyan) and imaged using confocal microscopy for both F-actin and the bacterial constitutive signal. Quantification from confocal images for the (C) length and (D) width in μm. Black or blue circles represent cells from two independent experiments. Statistical analysis was performed with one-way ANOVA and Tukey’s multiple comparison test: *P < 0.05, **P < 0.01, ***P < 0.001, ****P < 0.0001, ns = not significant. (E-F) Two representative fields of view were selected to show the movement of both genotypes using temporal coloring. Streaks of colors represent longer movement.

