## Supplemental Table 9 for "Macrophage factors that restrict *Staphylococcus aureus* growth identified through an image-based CRISPR screen"

Table S9: Sequence of reporter plasmids used in the study. gBlocks were utilized to codon-optimize the sequences for *S. aureus.*

Color coding:

Sequence = overlapping regions with pOS1

Sequence = Restriction enzymes

Sequence = Stop codons in every ORF

Sequence = GFP coding sequence

| Plasmid | Insert sequence with GFP |
| --- | --- |
| pOS1-P_neg_GFP (promoterless control strain) | gccttaaagacgatccggggaattcGTTAACTAATTAATTTAAGAAGGAGATATACATATGGTTAGTAAGGGAGAAGAGTTGTTTACAGGCGTAGTCCCAATATTGGTTGAGTTGGATGGAGACGTTAATGGACACAAATTCTCAGTGTCTGGTGAAGGAGAGGGCGATGCGACGTACGGTAAGTTGACATTAAAGTTCATTTGCACGACAGGTAAGTTACCGGTCCCGTGGCCGACATTGGTCACTACTTTAACTTATGGAGTACAGTGCTTTTCACGTTATCCAGACCATATGAAGCAGCATGATTTTTTTAAGTCAGCAATGCCGGAGGGATACGTGCAGGAAAGAACAATCTTCTTCAAAGACGACGGTAACTATAAGACGCGAGCGGAGGTCAAATTCGAGGGAGACACATTGGTTAATCGTATAGAATTGAAAGGCATAGATTTCAAGGAAGACGGAAACATTTTAGGCCATAAATTGGAATATAACTACAATTCTCATAATGTTTACATCATGGCTGACAAGCAAAAAAATGGCATCAAAGTAAATTTTAAAATTCGTCACAATATAGAAGACGGTTCTGTGCAGTTGGCTGACCACTATCAGCAAAACACGCCGATTGGTGACGGTCCAGTTTTATTGCCTGATAACCACTATTTATCTACACAGAGTGCATTATCAAAGGATCCAAACGAGAAGCGAGATCACATGGTATTATTGGAGTTCGTTACAGCAGCTGGAATTACATTGGGTATGGACGAGTTGTATAAGTAAggatccaaacaagggggtagtgttt |
| pOS1-P*_lrgA_*GFP | gccttaaagacgatccggggaattcCGATAAAATTCACATGTTAAAGCAACAAAATATTATTGGGATTGGCACACATAATGGTATTACAACCATACATACAACGAATCATAAATACGAAACAACAGAGCCATTGAATCGTTATGAAAAACGATTGAATCCCACTTATTTTATACGTATTCATCGTTCATATATTATTAACACGAAACACATTAAAGAAGTGCAACAATGGTTTAACTATACTTATATGGTAATATTGACAAATGGTGTCAAGATGCAAGTTGGACGTTCATTTATGAAAGATTTTAAAGCGTCGATAGGATTACTTTAACAGTAATCCTTTTTTTTATGCATTTTACCTATGATATTTTGTATTTCGGACTAAAAATCACGCAAATCGAAGTGAGCCATCTATACTTTAGTTAAATCAAACGGTTAACTAATTAATTTAAGAAGGAGATATACATATGGTTAGTAAGGGAGAAGAGTTGTTTACAGGCGTAGTCCCAATATTGGTTGAGTTGGATGGAGACGTTAATGGACACAAATTCTCAGTGTCTGGTGAAGGAGAGGGCGATGCGACGTACGGTAAGTTGACATTAAAGTTCATTTGCACGACAGGTAAGTTACCGGTCCCGTGGCCGACATTGGTCACTACTTTAACTTATGGAGTACAGTGCTTTTCACGTTATCCAGACCATATGAAGCAGCATGATTTTTTTAAGTCAGCAATGCCGGAGGGATACGTGCAGGAAAGAACAATCTTCTTCAAAGACGACGGTAACTATAAGACGCGAGCGGAGGTCAAATTCGAGGGAGACACATTGGTTAATCGTATAGAATTGAAAGGCATAGATTTCAAGGAAGACGGAAACATTTTAGGCCATAAATTGGAATATAACTACAATTCTCATAATGTTTACATCATGGCTGACAAGCAAAAAAATGGCATCAAAGTAAATTTTAAAATTCGTCACAATATAGAAGACGGTTCTGTGCAGTTGGCTGACCACTATCAGCAAAACACGCCGATTGGTGACGGTCCAGTTTTATTGCCTGATAACCACTATTTATCTACACAGAGTGCATTATCAAAGGATCCAAACGAGAAGCGAGATCACATGGTATTATTGGAGTTCGTTACAGCAGCTGGAATTACATTGGGTATGGACGAGTTGTATAAGTAAggatccaaacaagggggtagtgttt |
| pOS1-P*_mprF_*GFP | gccttaaagacgatccggggaattcGTATAGATAACCATATTGTTCTGTTTGAGATAGAAATATTTTCTATTTACTTCTTAATACAGATATCAATATGACAAAAGTGTTATATAAATCAAAGGTAAATGATATGCTATTTTTATGGTTTATATGATATATTTTGATTTATAACAGAAATAATTAGAATTGATGTGAAAAAATGAATCAGTTAACTAATTAATTTAAGAAGGAGATATACATATGGTTAGTAAGGGAGAAGAGTTGTTTACAGGCGTAGTCCCAATATTGGTTGAGTTGGATGGAGACGTTAATGGACACAAATTCTCAGTGTCTGGTGAAGGAGAGGGCGATGCGACGTACGGTAAGTTGACATTAAAGTTCATTTGCACGACAGGTAAGTTACCGGTCCCGTGGCCGACATTGGTCACTACTTTAACTTATGGAGTACAGTGCTTTTCACGTTATCCAGACCATATGAAGCAGCATGATTTTTTTAAGTCAGCAATGCCGGAGGGATACGTGCAGGAAAGAACAATCTTCTTCAAAGACGACGGTAACTATAAGACGCGAGCGGAGGTCAAATTCGAGGGAGACACATTGGTTAATCGTATAGAATTGAAAGGCATAGATTTCAAGGAAGACGGAAACATTTTAGGCCATAAATTGGAATATAACTACAATTCTCATAATGTTTACATCATGGCTGACAAGCAAAAAAATGGCATCAAAGTAAATTTTAAAATTCGTCACAATATAGAAGACGGTTCTGTGCAGTTGGCTGACCACTATCAGCAAAACACGCCGATTGGTGACGGTCCAGTTTTATTGCCTGATAACCACTATTTATCTACACAGAGTGCATTATCAAAGGATCCAAACGAGAAGCGAGATCACATGGTATTATTGGAGTTCGTTACAGCAGCTGGAATTACATTGGGTATGGACGAGTTGTATAAGTAAggatccaaacaagggggtagtgttt |
| pOS1-P*_atl_*GFP | gccttaaagacgatccggg*gaattc*ACTGCTCGAATACGCCCTATTAATGAAACAACTGTCAAAATAGAACGAGTAGCTGTGATGAAATCACATCGTGGACAAGGAATGGGTAGAATGCTTATGCAAGCTGTAGAATCATTAGCTAAAGATGAAGGTTTTTACGTAGCTACTATGAATGCCCAATGTCATGCTATCCCATTTTATGAAAGTTTAAACTTTAAAATGAGAGGTAATATATTTCTTGAGGAAGGCATCGAGCATATTGAAATGACAAAAAAGTTAACCTCGCTTAATTAAAAAAAGTTGTATCTATTTTAGAAACATTTGTAATAAACCAATTCTTAAATTGACATCAATTCTATTTGATTTGTCACGTCACCATTGAGATTCAAAATTTTTTTCATTTTTTTACAGTGAAAATGTAAATTAAGAGTATATTACAAATTGGTTAAATACGCACAGGTATATAAAACAGGTACTATAATGTTAGTAATAATTAATAAATGTTAGGAGTAATAAATAGAGTTAACTAATTAATTTAAGAAGGAGATATACATATGGTTAGTAAGGGAGAAGAGTTGTTTACAGGCGTAGTCCCAATATTGGTTGAGTTGGATGGAGACGTTAATGGACACAAATTCTCAGTGTCTGGTGAAGGAGAGGGCGATGCGACGTACGGTAAGTTGACATTAAAGTTCATTTGCACGACAGGTAAGTTACCGGTCCCGTGGCCGACATTGGTCACTACTTTAACTTATGGAGTACAGTGCTTTTCACGTTATCCAGACCATATGAAGCAGCATGATTTTTTTAAGTCAGCAATGCCGGAGGGATACGTGCAGGAAAGAACAATCTTCTTCAAAGACGACGGTAACTATAAGACGCGAGCGGAGGTCAAATTCGAGGGAGACACATTGGTTAATCGTATAGAATTGAAAGGCATAGATTTCAAGGAAGACGGAAACATTTTAGGCCATAAATTGGAATATAACTACAATTCTCATAATGTTTACATCATGGCTGACAAGCAAAAAAATGGCATCAAAGTAAATTTTAAAATTCGTCACAATATAGAAGACGGTTCTGTGCAGTTGGCTGACCACTATCAGCAAAACACGCCGATTGGTGACGGTCCAGTTTTATTGCCTGATAACCACTATTTATCTACACAGAGTGCATTATCAAAGGATCCAAACGAGAAGCGAGATCACATGGTATTATTGGAGTTCGTTACAGCAGCTGGAATTACATTGGGTATGGACGAGTTGTATAAGTAAggatccaaacaagggggtagtgttt |
| pOS1-P*_uhpT_*GFP | gccttaaagacgatccggggaattcAGTACATAAATATGTTTCTAAGTATGTGTTTATGTTCAGTATTTTGGATAATTTAATAATTTTAAGGATATTAAGCGCTTACACCGACGTGATATATTTGGCTTAACGAAAATGATTGAGGTGACAGAGGTTAACTAATTAATTTAAGAAGGAGATATACATATGGTTAGTAAGGGAGAAGAGTTGTTTACAGGCGTAGTCCCAATATTGGTTGAGTTGGATGGAGACGTTAATGGACACAAATTCTCAGTGTCTGGTGAAGGAGAGGGCGATGCGACGTACGGTAAGTTGACATTAAAGTTCATTTGCACGACAGGTAAGTTACCGGTCCCGTGGCCGACATTGGTCACTACTTTAACTTATGGAGTACAGTGCTTTTCACGTTATCCAGACCATATGAAGCAGCATGATTTTTTTAAGTCAGCAATGCCGGAGGGATACGTGCAGGAAAGAACAATCTTCTTCAAAGACGACGGTAACTATAAGACGCGAGCGGAGGTCAAATTCGAGGGAGACACATTGGTTAATCGTATAGAATTGAAAGGCATAGATTTCAAGGAAGACGGAAACATTTTAGGCCATAAATTGGAATATAACTACAATTCTCATAATGTTTACATCATGGCTGACAAGCAAAAAAATGGCATCAAAGTAAATTTTAAAATTCGTCACAATATAGAAGACGGTTCTGTGCAGTTGGCTGACCACTATCAGCAAAACACGCCGATTGGTGACGGTCCAGTTTTATTGCCTGATAACCACTATTTATCTACACAGAGTGCATTATCAAAGGATCCAAACGAGAAGCGAGATCACATGGTATTATTGGAGTTCGTTACAGCAGCTGGAATTACATTGGGTATGGACGAGTTGTATAAGTAAggatccaaacaagggggtagtgttt |
| pOS1-P*_hrtA_*GFP | gccttaaagacgatccggggaattcGCACCATAGCTATAAACTCCCTTATCTTTTTCATTTATTATACATGTAAAATATTTTTGCGTAAAAAAACAATTGTTCATATTGAGTTCATATTTCAACCTTATACTGACGCTAAAGAAGAAATAGGGAGAAGTGAATCGATATGAAGTTAACTAATTAATTTAAGAAGGAGATATACATATGGTTAGTAAGGGAGAAGAGTTGTTTACAGGCGTAGTCCCAATATTGGTTGAGTTGGATGGAGACGTTAATGGACACAAATTCTCAGTGTCTGGTGAAGGAGAGGGCGATGCGACGTACGGTAAGTTGACATTAAAGTTCATTTGCACGACAGGTAAGTTACCGGTCCCGTGGCCGACATTGGTCACTACTTTAACTTATGGAGTACAGTGCTTTTCACGTTATCCAGACCATATGAAGCAGCATGATTTTTTTAAGTCAGCAATGCCGGAGGGATACGTGCAGGAAAGAACAATCTTCTTCAAAGACGACGGTAACTATAAGACGCGAGCGGAGGTCAAATTCGAGGGAGACACATTGGTTAATCGTATAGAATTGAAAGGCATAGATTTCAAGGAAGACGGAAACATTTTAGGCCATAAATTGGAATATAACTACAATTCTCATAATGTTTACATCATGGCTGACAAGCAAAAAAATGGCATCAAAGTAAATTTTAAAATTCGTCACAATATAGAAGACGGTTCTGTGCAGTTGGCTGACCACTATCAGCAAAACACGCCGATTGGTGACGGTCCAGTTTTATTGCCTGATAACCACTATTTATCTACACAGAGTGCATTATCAAAGGATCCAAACGAGAAGCGAGATCACATGGTATTATTGGAGTTCGTTACAGCAGCTGGAATTACATTGGGTATGGACGAGTTGTATAAGTAAggatccaaacaagggggtagtgttt |
| pOS1-P*_cysJ_*GFP | gccttaaagacgatccggggaattcATTTAAATTTGAGCGCTTAGTATGCAAATAACACAAGAGCCTCTTAATGATGTACTAATAGTATGTTATTAGGAGGCATTTTATATTTAGAAAATCAGTAATTTGACCTATTTTACTGAAAGGCTGATTTGGTACATAATAAATAGTAAATAAATAAAAAATAACAACGATGCATTACTGTATGCATTAATAACTGACACGACATAATCAAAGTTTTGTCTGAATTACTGATAATGTCATTCAAGCAACATGAAGGTTGTAAATATTTGCAAGTATAACTATCAGACACAACTCAAGTTTGTTTTAATTTATACCATACATATTAAAAAATTGACTAAACTATCGATAAAAAAAGAGTCAATCATCTATTTCAAGTTTATTGAGGTGAAAACATGTTAACTAATTAATTTAAGAAGGAGATATACATATGGTTAGTAAGGGAGAAGAGTTGTTTACAGGCGTAGTCCCAATATTGGTTGAGTTGGATGGAGACGTTAATGGACACAAATTCTCAGTGTCTGGTGAAGGAGAGGGCGATGCGACGTACGGTAAGTTGACATTAAAGTTCATTTGCACGACAGGTAAGTTACCGGTCCCGTGGCCGACATTGGTCACTACTTTAACTTATGGAGTACAGTGCTTTTCACGTTATCCAGACCATATGAAGCAGCATGATTTTTTTAAGTCAGCAATGCCGGAGGGATACGTGCAGGAAAGAACAATCTTCTTCAAAGACGACGGTAACTATAAGACGCGAGCGGAGGTCAAATTCGAGGGAGACACATTGGTTAATCGTATAGAATTGAAAGGCATAGATTTCAAGGAAGACGGAAACATTTTAGGCCATAAATTGGAATATAACTACAATTCTCATAATGTTTACATCATGGCTGACAAGCAAAAAAATGGCATCAAAGTAAATTTTAAAATTCGTCACAATATAGAAGACGGTTCTGTGCAGTTGGCTGACCACTATCAGCAAAACACGCCGATTGGTGACGGTCCAGTTTTATTGCCTGATAACCACTATTTATCTACACAGAGTGCATTATCAAAGGATCCAAACGAGAAGCGAGATCACATGGTATTATTGGAGTTCGTTACAGCAGCTGGAATTACATTGGGTATGGACGAGTTGTATAAGTAAggatccaaacaagggggtagtgttt |
| pOS1-P*_cap8A_*GFP | gccttaaagacgatccggggaattcGCATTTGAAGATCAATGTACAACTGCTAATCCTAAAGAAGCACTAATCAGTGAAATCAAAGATATCATTCAAACATCATATGATTATAAGCAATAATCTATCTGATAATAATCATCTAACTCACCTGAAATTACAAAAGTAAAAAATGCCACATAAACTTTAAGTCGATAATCATTATACGGTTATCGGCTTTTATTTATTGCCAAATCTTCAGAGAGATACAAACTAGACAATCATTTTTTTAAATAAAGAAAATATTAAGATTGATACTCATTTCACAAACTATTACTACTTTAGAGTATAATTATTTTTAATTTCATATAAATAAAAAGGCGAAAATAATGCGGTTTAAAAGTAATTAATTGTTTAAACGATATGTAATATGTAAATACTATATATATAATACCAATTTTAATGAAAATTTTTAAGGGAGGTAAATAATGGAAAGTACATTAGAATTAACAAAAATTAAAGAAGTATTACAAAAAAACTTGAAGATTTTAATTATTTTACCGCTATTATTTTTAATTATTAGCGCTATTGTTACATTTTTCGTCTTATCACCTAAATATCAAGCTAATACTCAAATTTTAGTGAATCAAACTAAGGGTGACAATCCTCAGTTTATGGCGCAAGAGGTTCAAAGTAATATTCAACTTGTAAATACGTTAACTAATTAATTTAAGAAGGAGATATACATATGGTTAGTAAGGGAGAAGAGTTGTTTACAGGCGTAGTCCCAATATTGGTTGAGTTGGATGGAGACGTTAATGGACACAAATTCTCAGTGTCTGGTGAAGGAGAGGGCGATGCGACGTACGGTAAGTTGACATTAAAGTTCATTTGCACGACAGGTAAGTTACCGGTCCCGTGGCCGACATTGGTCACTACTTTAACTTATGGAGTACAGTGCTTTTCACGTTATCCAGACCATATGAAGCAGCATGATTTTTTTAAGTCAGCAATGCCGGAGGGATACGTGCAGGAAAGAACAATCTTCTTCAAAGACGACGGTAACTATAAGACGCGAGCGGAGGTCAAATTCGAGGGAGACACATTGGTTAATCGTATAGAATTGAAAGGCATAGATTTCAAGGAAGACGGAAACATTTTAGGCCATAAATTGGAATATAACTACAATTCTCATAATGTTTACATCATGGCTGACAAGCAAAAAAATGGCATCAAAGTAAATTTTAAAATTCGTCACAATATAGAAGACGGTTCTGTGCAGTTGGCTGACCACTATCAGCAAAACACGCCGATTGGTGACGGTCCAGTTTTATTGCCTGATAACCACTATTTATCTACACAGAGTGCATTATCAAAGGATCCAAACGAGAAGCGAGATCACATGGTATTATTGGAGTTCGTTACAGCAGCTGGAATTACATTGGGTATGGACGAGTTGTATAAGTAAggatccaaacaagggggtagtgttt |
| pOS1-P*_pstS_*GFP | gccttaaagacgatccggggaattcTACATGTTAATACGTAGTATTAATGGCGAGACTCCTGAGGGAGCAGTGCCAGTCGAAGACAGGGGCCCCAACACAGAAGCTGACATATAGTCAGCTTACAACAATGTGCCGGTTGGGGTGGCTGAGACGGCACCCTAGGAAGGGACCCGTCATCAAAAATTCTATTTATAGAATTTTACAGTAATGTGACAGACGGGCAAAGCGAAGCCATTCAATACGAAGTATTGTATAAATAGAGAACAGCAGTAAGATATTTTCTAATTGAAAATTATCTTACTGCTGTTTTTTTAGGGATTTATGTCCCAGCCATTTTTGTATTCATATTTAAATTTCGATAATTTTTCAGGAAGCATTTTAATTTTACTAATGAAGCAATATTTTTTAGATTAACAAAAATTAATATTTACATTTTCTTAACAATTTTTTATGTAACATTTACAGTTTCTAAAAATGAGGTTAATAATTCAAGGTTAAGATAAAGATGTAATCAATACAAATACTATTTGTTGTTCATACAGGGAGGATATTTCAGTTAACTAATTAATTTAAGAAGGAGATATACATATGGTTAGTAAGGGAGAAGAGTTGTTTACAGGCGTAGTCCCAATATTGGTTGAGTTGGATGGAGACGTTAATGGACACAAATTCTCAGTGTCTGGTGAAGGAGAGGGCGATGCGACGTACGGTAAGTTGACATTAAAGTTCATTTGCACGACAGGTAAGTTACCGGTCCCGTGGCCGACATTGGTCACTACTTTAACTTATGGAGTACAGTGCTTTTCACGTTATCCAGACCATATGAAGCAGCATGATTTTTTTAAGTCAGCAATGCCGGAGGGATACGTGCAGGAAAGAACAATCTTCTTCAAAGACGACGGTAACTATAAGACGCGAGCGGAGGTCAAATTCGAGGGAGACACATTGGTTAATCGTATAGAATTGAAAGGCATAGATTTCAAGGAAGACGGAAACATTTTAGGCCATAAATTGGAATATAACTACAATTCTCATAATGTTTACATCATGGCTGACAAGCAAAAAAATGGCATCAAAGTAAATTTTAAAATTCGTCACAATATAGAAGACGGTTCTGTGCAGTTGGCTGACCACTATCAGCAAAACACGCCGATTGGTGACGGTCCAGTTTTATTGCCTGATAACCACTATTTATCTACACAGAGTGCATTATCAAAGGATCCAAACGAGAAGCGAGATCACATGGTATTATTGGAGTTCGTTACAGCAGCTGGAATTACATTGGGTATGGACGAGTTGTATAAGTAAggatccaaacaagggggtagtgttt |
| pOS1-P*_mgrA_*GFP | gccttaaagacgatccggggaattcACGTCCCCTTTTAAAGCAATGGCTTTTAGTTCATAGACAAGTTCTTGTTTAAGATCGCAACAAACACAACCATTAATCAATGAATGGACTTCAATTTCATTTGAAATACTATTGCTATCAATATCAAAAGTACCGAATTCATTCATGATGATTTTAATTTTCTCATCATTTTTTAATAATTCACTAATATAATGTGTCAGTAACGTGGTTTTACCACTACCCAAAAATCCGTTAATTATGGATATTCTTATTGTTAACTAATTAATTTAAGAAGGAGATATACATATGGTTAGTAAGGGAGAAGAGTTGTTTACAGGCGTAGTCCCAATATTGGTTGAGTTGGATGGAGACGTTAATGGACACAAATTCTCAGTGTCTGGTGAAGGAGAGGGCGATGCGACGTACGGTAAGTTGACATTAAAGTTCATTTGCACGACAGGTAAGTTACCGGTCCCGTGGCCGACATTGGTCACTACTTTAACTTATGGAGTACAGTGCTTTTCACGTTATCCAGACCATATGAAGCAGCATGATTTTTTTAAGTCAGCAATGCCGGAGGGATACGTGCAGGAAAGAACAATCTTCTTCAAAGACGACGGTAACTATAAGACGCGAGCGGAGGTCAAATTCGAGGGAGACACATTGGTTAATCGTATAGAATTGAAAGGCATAGATTTCAAGGAAGACGGAAACATTTTAGGCCATAAATTGGAATATAACTACAATTCTCATAATGTTTACATCATGGCTGACAAGCAAAAAAATGGCATCAAAGTAAATTTTAAAATTCGTCACAATATAGAAGACGGTTCTGTGCAGTTGGCTGACCACTATCAGCAAAACACGCCGATTGGTGACGGTCCAGTTTTATTGCCTGATAACCACTATTTATCTACACAGAGTGCATTATCAAAGGATCCAAACGAGAAGCGAGATCACATGGTATTATTGGAGTTCGTTACAGCAGCTGGAATTACATTGGGTATGGACGAGTTGTATAAGTAAggatccaaacaagggggtagtgttt |
| pOS1-P*_qox_*GFP | gccttaaagacgatccggggaattcGCTATTCTCAACTTTCCTTTTAAATATGAAGCAATTTTTTCAAAAACGCTATTAGTCACAAAATGTACACATAATTTTAACAAATGTGTGAACCCACGTCACACCTTGATTTATCAACATTTTTGATACAATTTTATTAATTTTTTTCCCATAAGCCCTTGTAAATATTGTGTAATAACTTAAAATTAATGTTAAGCCCTACATTTGTAGTATTAGGAGGTCAAAAAGTTAACTAATTAATTTAAGAAGGAGATATACATATGGTTAGTAAGGGAGAAGAGTTGTTTACAGGCGTAGTCCCAATATTGGTTGAGTTGGATGGAGACGTTAATGGACACAAATTCTCAGTGTCTGGTGAAGGAGAGGGCGATGCGACGTACGGTAAGTTGACATTAAAGTTCATTTGCACGACAGGTAAGTTACCGGTCCCGTGGCCGACATTGGTCACTACTTTAACTTATGGAGTACAGTGCTTTTCACGTTATCCAGACCATATGAAGCAGCATGATTTTTTTAAGTCAGCAATGCCGGAGGGATACGTGCAGGAAAGAACAATCTTCTTCAAAGACGACGGTAACTATAAGACGCGAGCGGAGGTCAAATTCGAGGGAGACACATTGGTTAATCGTATAGAATTGAAAGGCATAGATTTCAAGGAAGACGGAAACATTTTAGGCCATAAATTGGAATATAACTACAATTCTCATAATGTTTACATCATGGCTGACAAGCAAAAAAATGGCATCAAAGTAAATTTTAAAATTCGTCACAATATAGAAGACGGTTCTGTGCAGTTGGCTGACCACTATCAGCAAAACACGCCGATTGGTGACGGTCCAGTTTTATTGCCTGATAACCACTATTTATCTACACAGAGTGCATTATCAAAGGATCCAAACGAGAAGCGAGATCACATGGTATTATTGGAGTTCGTTACAGCAGCTGGAATTACATTGGGTATGGACGAGTTGTATAAGTAAggatccaaacaagggggtagtgttt |
| pOS1-P*_NWMN1231_*GFP | gccttaaagacgatccggggaattcTTTATTTGTAAGGAGTCTCGATTATAGAGGCTCTTTTTATTTTGCCCAAAATTAAAATAACGATAAATATATTATGTAAATCTAATAATGACATTTGTCATTTCAAATCTATGACAAAGTGTTCTATTTTAAATCTAATAAATTTACTAATATTAAATTAAGAAAAAAATAGAGGTGATTAAAGTTAACTAATTAATTTAAGAAGGAGATATACATATGGTTAGTAAGGGAGAAGAGTTGTTTACAGGCGTAGTCCCAATATTGGTTGAGTTGGATGGAGACGTTAATGGACACAAATTCTCAGTGTCTGGTGAAGGAGAGGGCGATGCGACGTACGGTAAGTTGACATTAAAGTTCATTTGCACGACAGGTAAGTTACCGGTCCCGTGGCCGACATTGGTCACTACTTTAACTTATGGAGTACAGTGCTTTTCACGTTATCCAGACCATATGAAGCAGCATGATTTTTTTAAGTCAGCAATGCCGGAGGGATACGTGCAGGAAAGAACAATCTTCTTCAAAGACGACGGTAACTATAAGACGCGAGCGGAGGTCAAATTCGAGGGAGACACATTGGTTAATCGTATAGAATTGAAAGGCATAGATTTCAAGGAAGACGGAAACATTTTAGGCCATAAATTGGAATATAACTACAATTCTCATAATGTTTACATCATGGCTGACAAGCAAAAAAATGGCATCAAAGTAAATTTTAAAATTCGTCACAATATAGAAGACGGTTCTGTGCAGTTGGCTGACCACTATCAGCAAAACACGCCGATTGGTGACGGTCCAGTTTTATTGCCTGATAACCACTATTTATCTACACAGAGTGCATTATCAAAGGATCCAAACGAGAAGCGAGATCACATGGTATTATTGGAGTTCGTTACAGCAGCTGGAATTACATTGGGTATGGACGAGTTGTATAAGTAAggatccaaacaagggggtagtgttt |
| pOS1-P*_psmβ1_*GFP | gccttaaagacgatccggggaattcGGCTTAGAAGGCCATTGCTCTATCCAGCTGAGCTACCAGGACACGTTTAACAACACAAGAATTATTATATCTAAATGAACTTAAATTAGCAATACCTTGTAAATAAAAAATGTTTATATTTTTCACTATTATAGAGCTATTTATCTAAAAAGGTTCAATAAGACTTAAATACGAATTCAGGCAACTTAATTGTGTTAAATACAGTTTTGAATGCCTAACTGTATTTCTTTTCTCTTTAAAATACAGTTAAGTACATTATAAGATGTTGTGCGGATAAACAAACTAATTGTATCAAATTTATTTTAAAATAACAACAACAAAACGATAAGCGAATAACATTTCGGTGATTTAAAAGCTACGCACGTTTTTGTTATCTTCAAATTTAAATTTTAAGGAGTGTTTTCAATGGAAGGTTTATTTAACGCAATTAAAGATACCGGTTAACTAATTAATTTAAGAAGGAGATATACATATGGTTAGTAAGGGAGAAGAGTTGTTTACAGGCGTAGTCCCAATATTGGTTGAGTTGGATGGAGACGTTAATGGACACAAATTCTCAGTGTCTGGTGAAGGAGAGGGCGATGCGACGTACGGTAAGTTGACATTAAAGTTCATTTGCACGACAGGTAAGTTACCGGTCCCGTGGCCGACATTGGTCACTACTTTAACTTATGGAGTACAGTGCTTTTCACGTTATCCAGACCATATGAAGCAGCATGATTTTTTTAAGTCAGCAATGCCGGAGGGATACGTGCAGGAAAGAACAATCTTCTTCAAAGACGACGGTAACTATAAGACGCGAGCGGAGGTCAAATTCGAGGGAGACACATTGGTTAATCGTATAGAATTGAAAGGCATAGATTTCAAGGAAGACGGAAACATTTTAGGCCATAAATTGGAATATAACTACAATTCTCATAATGTTTACATCATGGCTGACAAGCAAAAAAATGGCATCAAAGTAAATTTTAAAATTCGTCACAATATAGAAGACGGTTCTGTGCAGTTGGCTGACCACTATCAGCAAAACACGCCGATTGGTGACGGTCCAGTTTTATTGCCTGATAACCACTATTTATCTACACAGAGTGCATTATCAAAGGATCCAAACGAGAAGCGAGATCACATGGTATTATTGGAGTTCGTTACAGCAGCTGGAATTACATTGGGTATGGACGAGTTGTATAAGTAAggatccaaacaagggggtagtgttt |
| pOS1-P*_narG_*GFP | gccttaaagacgatccggggaattcTCATATGATCCTATGAAGCAATTTTATGTAGTAAGTGGTTCTAAACATGACGCCCTTATGCTCTGTGAACATTTATATGACGAAGGTTATGGCTGTTTGCTAAACCCAAATGATACATCGAATGGCACATATCATTCGTCGCAATATGATTACTATGATGCATTTATTAAGCAGCAAGAAAATGTAACATATATTTCAACCGATCGTGCAGATGCTAATACAGTGTTATGTCACTAATTTATAAAAAATAAATGAATAAGTAAGGTTTCAACCGAGAGAATATATTCGTGTTGAAGCCTTATTTGTCGTTGTGCCAAATTTGAACGATTTAGATTGGCAATAAGCATGACCATACATGATTGTGTATTATTTCAATGAAATCCCGTTATTGATAGGGAAATTCCTTAAGTAATTAGGTGATTCCCTAATATTTTATGTTTGTGAAAAAAATGTACAATCTAATTAAAGCAATAGTCTTGGGCATTTTAAAGTATTTAAAAACACGACATCTACACATCGTATTTTTATACGTAGGAGGATATAAATGTTAACTAATTAATTTAAGAAGGAGATATACATATGGTTAGTAAGGGAGAAGAGTTGTTTACAGGCGTAGTCCCAATATTGGTTGAGTTGGATGGAGACGTTAATGGACACAAATTCTCAGTGTCTGGTGAAGGAGAGGGCGATGCGACGTACGGTAAGTTGACATTAAAGTTCATTTGCACGACAGGTAAGTTACCGGTCCCGTGGCCGACATTGGTCACTACTTTAACTTATGGAGTACAGTGCTTTTCACGTTATCCAGACCATATGAAGCAGCATGATTTTTTTAAGTCAGCAATGCCGGAGGGATACGTGCAGGAAAGAACAATCTTCTTCAAAGACGACGGTAACTATAAGACGCGAGCGGAGGTCAAATTCGAGGGAGACACATTGGTTAATCGTATAGAATTGAAAGGCATAGATTTCAAGGAAGACGGAAACATTTTAGGCCATAAATTGGAATATAACTACAATTCTCATAATGTTTACATCATGGCTGACAAGCAAAAAAATGGCATCAAAGTAAATTTTAAAATTCGTCACAATATAGAAGACGGTTCTGTGCAGTTGGCTGACCACTATCAGCAAAACACGCCGATTGGTGACGGTCCAGTTTTATTGCCTGATAACCACTATTTATCTACACAGAGTGCATTATCAAAGGATCCAAACGAGAAGCGAGATCACATGGTATTATTGGAGTTCGTTACAGCAGCTGGAATTACATTGGGTATGGACGAGTTGTATAAGTAAggatccaaacaagggggtagtgttt |
| pOS1-P*_ctsR_*GFP | gccttaaagacgatccggggaattcAAGAATGGTGGTTGCTTAGGATCGATATATTGAATACCACCGAATACAAAGTTAACACCATCTGCTGCTTTTAATAATAAGTAGTTAAAACCGTTTGAAATACCACCAATAACCTTGATTCCCATTGTAGTTTTAAGCAAGATAAATGCAAAGATAAGCTGAATTGCAAGTAAAATTCCTACATATTTCCAGCGAATATTTTTCCTGTCTGAGCTAAATAGAAACGCAAGTGCTAAAAAGAAGATAATTCCGATAATCCCAATTAGAATATGCATATATTTCTCATTCCTTTAGTTTTTTCTACAATCTATCATACAATAAAATGGAAGGGCTAACATCATAAATTTTTGAAAATATAAAAACAAATTAATTGAAAAAGGTCAAAATAGGTCATATAATATAGTCAAAGAAGGTCAAAAAGGGGTGATATAGTTAACTAATTAATTTAAGAAGGAGATATACATATGGTTAGTAAGGGAGAAGAGTTGTTTACAGGCGTAGTCCCAATATTGGTTGAGTTGGATGGAGACGTTAATGGACACAAATTCTCAGTGTCTGGTGAAGGAGAGGGCGATGCGACGTACGGTAAGTTGACATTAAAGTTCATTTGCACGACAGGTAAGTTACCGGTCCCGTGGCCGACATTGGTCACTACTTTAACTTATGGAGTACAGTGCTTTTCACGTTATCCAGACCATATGAAGCAGCATGATTTTTTTAAGTCAGCAATGCCGGAGGGATACGTGCAGGAAAGAACAATCTTCTTCAAAGACGACGGTAACTATAAGACGCGAGCGGAGGTCAAATTCGAGGGAGACACATTGGTTAATCGTATAGAATTGAAAGGCATAGATTTCAAGGAAGACGGAAACATTTTAGGCCATAAATTGGAATATAACTACAATTCTCATAATGTTTACATCATGGCTGACAAGCAAAAAAATGGCATCAAAGTAAATTTTAAAATTCGTCACAATATAGAAGACGGTTCTGTGCAGTTGGCTGACCACTATCAGCAAAACACGCCGATTGGTGACGGTCCAGTTTTATTGCCTGATAACCACTATTTATCTACACAGAGTGCATTATCAAAGGATCCAAACGAGAAGCGAGATCACATGGTATTATTGGAGTTCGTTACAGCAGCTGGAATTACATTGGGTATGGACGAGTTGTATAAGTAAggatccaaacaagggggtagtgttt |
| pOS1-P*_efb_*GFP | gccttaaagacgatccggggaattcAAGGATTTCTAAAGTCATAAATTATATCAATAATTTGATGGTTAAAATATGGAGTAGCAAAATTCTTGAAATTCAGAAATGTAGTGACACAAATATTAATGTTTAGTTAATAAATAGTTAATGTAGTTTTTTGTATCTGTCTATTATTATAAATATATACAAAATAAATATTTGAGGATAGGTGTTATTAATTGTTAACTAATTAATTTAAGAAGGAGATATACATATGGTTAGTAAGGGAGAAGAGTTGTTTACAGGCGTAGTCCCAATATTGGTTGAGTTGGATGGAGACGTTAATGGACACAAATTCTCAGTGTCTGGTGAAGGAGAGGGCGATGCGACGTACGGTAAGTTGACATTAAAGTTCATTTGCACGACAGGTAAGTTACCGGTCCCGTGGCCGACATTGGTCACTACTTTAACTTATGGAGTACAGTGCTTTTCACGTTATCCAGACCATATGAAGCAGCATGATTTTTTTAAGTCAGCAATGCCGGAGGGATACGTGCAGGAAAGAACAATCTTCTTCAAAGACGACGGTAACTATAAGACGCGAGCGGAGGTCAAATTCGAGGGAGACACATTGGTTAATCGTATAGAATTGAAAGGCATAGATTTCAAGGAAGACGGAAACATTTTAGGCCATAAATTGGAATATAACTACAATTCTCATAATGTTTACATCATGGCTGACAAGCAAAAAAATGGCATCAAAGTAAATTTTAAAATTCGTCACAATATAGAAGACGGTTCTGTGCAGTTGGCTGACCACTATCAGCAAAACACGCCGATTGGTGACGGTCCAGTTTTATTGCCTGATAACCACTATTTATCTACACAGAGTGCATTATCAAAGGATCCAAACGAGAAGCGAGATCACATGGTATTATTGGAGTTCGTTACAGCAGCTGGAATTACATTGGGTATGGACGAGTTGTATAAGTAAggatccaaacaagggggtagtgttt |
