## Supplementary figures and images for "Macrophage factors that restrict *Staphylococcus aureus* growth identified through an image-based CRISPR screen"

### Supplemental Video 4

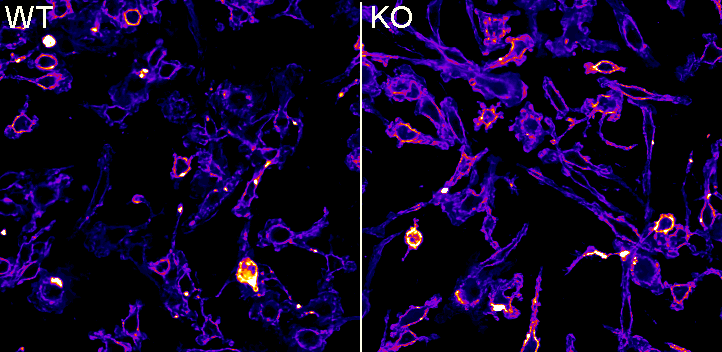
